# Integrative Analysis of Kinase Signalling and the Phosphoimmunopeptidome

**DOI:** 10.64898/2026.12.07.772053

**Authors:** Mohammadreza Dorvash, Jeremy Potriquet, Pavel Ryumin, Patricia T. Illing, Rochelle Ayala, Nathan P. Croft, Sri H. Ramarathinam, Anthony W. Purcell

**Affiliations:** Department of Biochemistry and Molecular Biology, Immunity Program, Biomedicine Discovery Institute; Monash University; Clayton 3800; Victoria; Australia.; SCIEX Australia, 495 Blackburn Road, Mount Waverley VIC 3150, Australia; SCIEX; 71 Four Valley Drive; Concord; Ontario L4K 4V8; Canada

## Abstract

T lymphocytes recognize their targets by surveying short peptide antigens that are displayed on the cell surface bound to Human Leukocyte Antigen (HLA) molecules. A small proportion of these peptides are exclusively generated in cancerous cells, due to the presence of novel cancer-specific antigens. These can include peptides bearing aberrant post-translational modifications (PTM) arising from cancer-associated oncogenic signaling events, and as such, these phosphopeptides may be exploited to elicit anti-tumour immune responses. Immunopeptidomics is the tandem mass spectrometry (MS/MS)-based study of these HLA-bound peptides. However, conventional collision-induced dissociation (CID) fragmentation of phosphopeptides during MS/MS acquisition often results in loss of the phosphate moiety, thereby diminishing the accuracy of site localization and hindering the correct identification of cancer-associated phosphopeptides. We have recently shown that incorporating Electron-Activated Dissociation (EAD) supplemented with CID (EAD x CID = ExCID) fragmentation improves immunopeptidome coverage by combining the sensitivity and familiar b/y ion series of CID with the complementary sequence information generated by EAD, thereby increasing peptide-spectrum match confidence and enhancing the identification of HLA ligands. Here, we also leverage this hybrid fragmentation technique to characterize phosphorylated HLA class-I and class-II bound peptides isolated from lymphoblastoid and pancreatic cancer cell lines. ExCID enabled confident localization of phosphorylation sites in both class-I and class-II bound phosphopeptides and the characterization of structural isomers of phosphoimmunopeptides. By integrating and comparing the proteome, phosphoproteome, and phosphoimmunopeptidome of Panc1, we systematically elucidated how key oncogenic phosphorylation events are reported in the immunopeptidome. Target prioritization for immunotherapy hinges on accurate characterization of peptide antigen sequences and PTM localization information. As such, this study underpins a critical step in target selection against oncogenic kinase signalling pathways in the rational design of immunotherapies.

**Highlights:**

- ExCID improves phosphoimmunopeptide identification.
- Isomeric phosphoimmunopeptides can be distinguished by ExCID, but not CID.
- Components of cell cycle and mitosis regulators are present in the phosphoimmunopeptidome.
- Immune-visible phosphosites show co-occurrence of HLA-binding and kinase recognition motifs.
- Phosphosites of different kinase families exhibit propensities for distinct HLA-allotypes.

**In brief:** In this work, we first evaluated ExCID based fragmentation for the analysis of phosphoimmunopeptides. Preserving the phosphate group during ExCID fragmentation can be exploited to improve site localization, enabling the distinction of phosphoisomers. We further employed ExCID to analyze Panc1 immunopeptides and identified phosphoimmunopeptides derived from cancer-associated cellular functions. We illustrated that the similarity of HLA-binding and the kinase recognition motifs plays an important role in the immune-visibility of phosphosites presented in the immunopeptidome of Panc1. This similarity may also shape the capacity of substrates of different kinase families to contribute phosphoimmunopeptides to different HLA-allotypes.

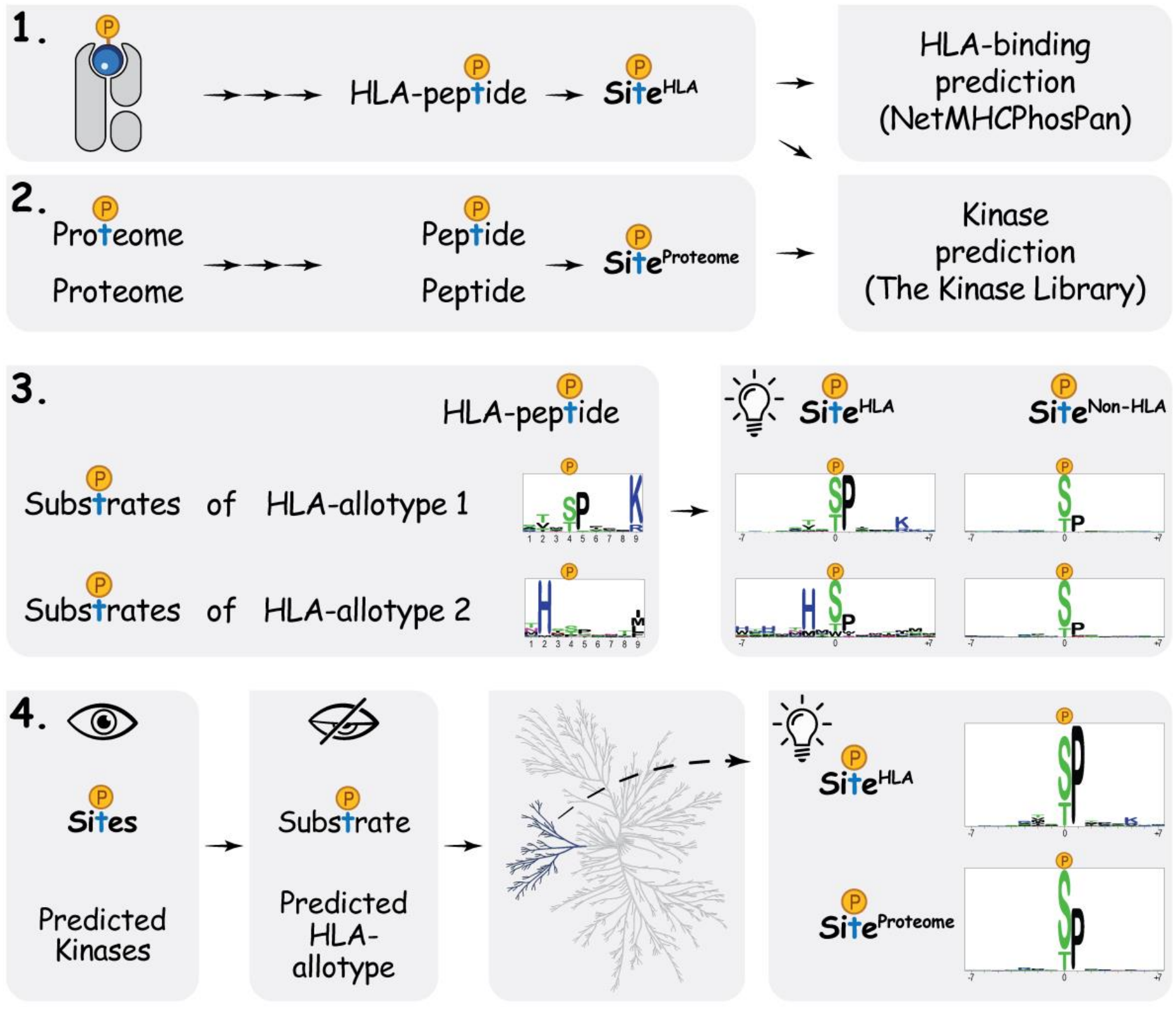

## Introduction

T cells monitor host cell protein expression via recognition of short peptide antigens, bound to Human Leukocyte Antigen (HLA) complexes and presented as a complex on the target cell surface. Immunopeptidomics is the tandem mass spectrometry (MS/MS)-based study of these HLA-bound peptide antigens (1). We have previously demonstrated that a range of tumor-associated antigens contribute to the immunopeptidome of pancreatic ductal adenocarcinoma (PDAC) (2). A variety of peptides contribute to the cancer immunopeptidome, such as mutation-bearing peptides (neopeptides) and peptides with post-translational modifications (PTM) derived from aberrant cancer-associated signalling events (3). It has been demonstrated that PTM-bearing antigens, particularly phosphorylated peptides, can elicit anti-tumour immune responses *in vitro* and *in vivo* (4–6). Thus, in this study, we focused on the phosphoimmunopeptidome of the pancreatic cancer cell line Panc1 to investigate how kinome activity is relayed to the immune system via the HLA class I pathway.

LC-MS/MS analysis of the immunopeptidome conventionally relies on collision-induced dissociation (CID) methods (1, 7). CID of peptides primarily produces *b*– and *y*-type fragments, which are well-suited for peptide identification (8). However, increased thermal vibration during CID can lead to neutral loss of labile PTMs, thereby impeding modification site localization (7, 9, 10), which can be further complicated in immunopeptides with diverse (non-tryptic) termini (3, 7, 11). Alternative methods for ion activation have long been of interest to PTM researchers. Namely, electron-transfer/capture dissociation (ETD and ECD), which are broadly referred to as electron-based methods (ExD) (7, 9, 10, 12). ExD methods utilize an electron to initiate specific gas-phase intramolecular radical reactions; while the electron in ETD is always a low-energy one, the kinetic energy of the electron in ECD reactions is tuneable over wider ranges. Unlike CID, ExD methods rarely cause any reactions involving the phosphate moiety, thereby preserving it at its original site (7, 9, 10, 13) and enabling confident site-localization. Pure ExD methods are known to be charge-state-dependent, and may suffer from low precursor consumption efficiency (9, 10). In 2012, Frese et al. (14) published their first successful implementation of ETD + high-energy collisional dissociation (EThcD) on a high-resolution Orbitrap platform. A year later, Frese et al. (13) demonstrated that EThcD is applicable to a proteome-wide phosphoproteomics analysis, and offers better site-localization than HCD alone. The Heck group later employed the EThcD in the analysis of the immunopeptidome, and demonstrated that unmodified (11, 15) and modified (11, 16–18) immunopeptides benefit from this ion activation method. These benefits included improved site localization in phosphorylated (11), methylated (19), and glycosylated (16, 18) immunopeptides, as well as improved sequence coverage in unmodified sequences, particularly those with challenging sequences such as those having an internal Arg or Pro residue (11, 15). Despite the improved fragmentation efficiency afforded by the collisional supplementation, the EThcD-based immunopeptidomics studies (11, 15, 17, 18, 20) explicitly excluded singly charged precursors from their data-dependent MS/MS acquisition (21).

Potriquet et al. (22) demonstrated that using electron-activated dissociation (EAD) supplemented with collisional activation (EAD x CID, hereafter, ExCID)) enhanced sequence coverage of challenging Proline-rich sequences and improved phosphosite localization in challenging tryptic peptides with multiple phosphorylation sites. Macauslane et al. (23) also demonstrated the applicability of ExCID in analyzing glycosylated tryptic peptides. We have previously demonstrated that this ExCID approach increases fragmentation yield, while preserving its ability to generate satellite fragments and differentiate isobaric amino acids (21). In another study, we demonstrated that ExCID can be utilized to study immunopeptides bearing fragmentation-labile cysteine modifications implicated in hypersensitivity reactions to Penicillins (24).

Having optimized the data-dependent ExCID method for immunopeptidomics analysis in our previous study (21), we first evaluated the performance of the optimal ExCID condition (KE = 6 eV for a 20 ms reaction) for phosphorylated immunopeptide analysis and assessed its ability to distinguish structural phosphoisomers by preserving site-localizing fragments. Having demonstrated the benefit of ExCID in our phosphoimmunopeptidome analysis, we interrogated the Zr-IMAC-enriched immunopeptides isolated from the pancreatic cancer cell line Panc1. Using CID, we observed that 1.6% and 82.8% of the unenriched and Zr-IMAC-enriched immunopeptides, respectively, were identified as phosphorylated. These ratios increased to 2.5% and 89.5%, respectively, when we employed ExCID. We then used a data-independent acquisition (DIA) workflow to analyze the corresponding proteome (library-free) and phosphoproteome (library-based) of Panc1 over an interferon-γ (IFN-γ) time-course treatment. Ultimately, we integrated the dynamic proteome, phosphoproteome, and phosphoimmunopeptidome of Panc1 cells. This integrated analysis revealed that phosphosites are not randomly represented within the immunopeptidome, but are selectively sampled when the sequence context surrounding the modified residue is compatible with the binding preferences of the HLA allotypes expressed by the cell. These findings suggest that HLA allotype-specific presentation of phosphopeptides may shape immune surveillance and influence protection or susceptibility in cancers driven by oncogenic kinase signaling.

## Experimental procedures

### Experimental design and rationale

#### Assessment of the optimal ExCID method for studying phosphorylated immunopeptides

We first evaluated our phosphoimmunopeptidomics approach using HLA-bound peptides isolated from the lymphoblastoid cell line C1R, transfected to express HLA-A*02:01 HLA class I allotype (C1R-A02 cells). Data-dependent acquisition (DDA) spectra of unenriched and Zr-IMAC-enriched HLA class I and class II bound immunopeptides isolated from C1R-A02 cells were analyzed using an optimized ExCID or CID method. Data were acquired in three technical replicates. Sequence characteristics of peptides identified using the hybrid ExCID method and standard CID were compared, with the expectation that fragmentation using ExCID does not bias the sequence characteristics of HLA-bound peptides in both enriched or unenriched samples. Phosphorylation sites were further cross-referenced with phosphosite databases (PhosphoSitePlus and Phospho-ELM). Additionally, we investigated the performance of ExCID in the characterization of peptides with potential phosphosite isomerism. We then manually interrogated the LC-MS/MS data of these isomers and confirmed the assignments by matching normalized retention time and MS/MS peak intensities to synthetic peptides.

#### Quantitative proteomics and phosphoproteomics analysis of the Panc1 cell line

Panc1 cells were grown under standard conditions in the presence or absence of the pro-inflammatory cytokine IFN-γ (2). Three biological replicates were collected at 0, 24, 48, and 72h as part of a time-course of IFN-γ treatment of Panc1 cells and were processed for quantitative proteomics and phosphoproteomics analyses. Proteomics and phosphoproteomics analysis were performed using data-independent acquisition (DIA), enabling more accurate and reproducible quantitation while reducing missing values across samples. The phosphoproteomics samples were also analyzed using DDA to generate an experimental spectral library for confident analysis of the DIA phosphoproteomics data.

#### Phosphopeptide discovery in Panc1 immunopeptidome enabled by ExCID

A separate set of large cell pellets was generated and processed to isolate HLA class I-bound peptides from both untreated and 72-h IFN-γ-treated conditions. Phosphoimmunopeptides were enriched from each sample using Zr-IMAC HP magnetic beads. Each unenriched and phosphoenriched sample was analyzed separately with DDA using CID or ExCID fragmentation. Due to sample limitations, only two technical replicates were acquired for each fragmentation mode. Phosphosites identified at the immunopeptidomics level (Site^HLA^) were analyzed together with phosphosites identified at the proteomics level (Site^Proteome^) to determine flanking sequence characteristics that influence presentation in the HLA class I bound peptide repertoire. We also utilized the Kinase Library tool (25, 26) to predict canonical kinases responsible for the HLA-peptidome-level phosphosites and analyzed their quantitative changes over the IFN-γ time-course.

### Cell culture and sample preparation for proteomics analysis

To prepare cell pellets for proteomics and phosphoproteomics analyses, Panc1 cells were grown in 10 cm cell culture petri dishes and were treated with IFN-γ at a concentration of 50 units/mL (2.5 ng/mL) for 0 (i.e., untreated), 24, 48, or 72 hours (h). Briefly, cells were cultured in Dulbecco’s Modified Eagle Medium (DMEM), with 10% fetal bovine serum (Gibco), 1x Penicillin/Streptomycin (Gibco), 1x (v/v) non-essential amino acids (Gibco), 5 mM HEPES buffer (Gibco), 2 mM L-glutamine (Gibco), and 50 µM β-mercaptoethanol (Sigma). Cells were incubated at 37 °C and 5% CO_2_. For IFN-γ treatment, Human IFN-γ (Miltenyi Biotech) was added to the media to a final concentration of 50 units/mL (=2.5 ng/mL). Cells were continuously exposed to IFN-γ prior to harvest. Three biological replicates were collected for each time point. Harvesting of cells at different time points were offset to align the experimental groups with the treatment endpoint. To harvest, the media was removed, cells were gently washed with PBS, and then the PBS was aspirated and discarded. According to a procedure adapted from (27), 1.5 mL of methanol was added to the plate, and the petri dish was immediately placed on a block of dry ice inside the biosafety cabinet. Cells were scraped off and transferred, together with methanol, into a labelled LoBind 2 mL microcentrifuge tube (Eppendorf). Microcentrifuge tubes were spun at 4000 g for 10 min at 4 °C. The supernatants were gently aspirated and discarded. Tubes containing the cell pellets were submerged in liquid nitrogen to freeze and then stored at –80 °C until the day of processing.

Panc1 cell pellets were processed according to a modified S-TRAP (Protifi) protocol adapted from (28). Briefly, cell pellets were lysed using aqueous 5% sodium dodecyl sulfate (SDS) (Sigma Aldrich) buffered with 50 mM triethylammonium bicarbonate (TEAB) (Sigma Aldrich). Eppendorf tubes were placed in a heat block at 95 °C for 5 min to deactivate any enzymatic activity, followed by probe sonication to shear the released DNA. Tubes were spun at room temperature for 10 min at 13000 g, and the clarified lysates were transferred to fresh and labelled microtubes. Disulfide bonds were reduced by adding tris(2-carboxyethyl) phosphine (TCEP) (Bond-Breaker, Life Technologies) to a final concentration of 20 mM, and then incubating at 65 °C for 15 min. Samples were cooled to room temperature, followed by the addition of an aqueous solution of the alkylating agent, iodoacetamide (IAA) (Sigma Aldrich), buffered with 50 mM TEAB to a final concentration of 20 mM IAA in the samples. The alkylation step was performed at room temperature for 15 min in the dark. Samples were acidified to denature proteins. Next, S-TRAP binding buffer (9:1 Methanol and Water, buffered using 100 mM TEAB, pH adjusted to 7.55) was added to induce colloid formation. Samples were transferred to S-TRAP filters and spun at 4000 g for 30 s. Proteins were trapped on the filters, and flow-throughs were discarded. Filters were washed with the binding buffer two more times to remove non-proteinaceous compounds. Proteins were digested by adding Trypsin Gold (V5280, Promega), dissolved in aqueous 50 mM TEAB, and incubated overnight at 37 °C. Tryptic peptides were recovered by consecutive addition of three elution buffers (aqueous 50 mM TEAB, aqueous 0.2% TFA, and 0.2% TFA in 1:1 Water and Acetonitrile), and centrifugation at 4000 g for 60 s in between elution washes. Flow-throughs were dried using a centrifugal vacuum concentrator. For unenriched proteomics experiments, peptides were mixed with iRT peptides (29) and diluted in MS loading buffer (aqueous 0.1% FA and 2% ACN) at 100 ng/µL for tryptic peptides and 25 fmol/µL per iRT peptide.

### HLA ligand preparation

A total of 3 x 10^9^ C1R-A*02:01 cells (for simplicity, referred to as C1R-A02) cells cultured as previously described (21) were collected and processed sequentially to isolate HLA-ligandomes using the pan-class I monoclonal antibody W6/32, followed by a 1:1:1 mixture of HLA class II monoclonal antibodies B721 (anti-HLA-DP), SPV-L3 (anti-HLA-DQ), and LB3.1 (anti-HLA-DR). A total of 1.2 x 10^9^ IFN-γ-treated and 1.2 x 10^9^ untreated Panc1 cells were also collected and processed to isolate their HLA class I peptidomes using W6/32 immunoprecipitation (21). Samples were desalted using preparative RP-HPLC. Approximately 1/10^th^ of the samples were used for unenriched immunopeptidomics analysis and the remaining 9/10^th^ of each sample was dried using a centrifugal vacuum concentrator and stored at –80°C until phosphopeptide enrichment.

### Enriching phosphorylated HLA-bound and tryptic peptides using Zr-IMAC

Dry immunopeptide samples of C1R-A02 and Panc1 were processed for Zr-IMAC enrichment. Panc1 tryptic peptides (100 µg total starting protein for each replicate) were directly subjected to the enrichment protocol after the S-TRAP protocol without desalting.

Dry peptides were reconstituted in Zr-IMAC loading buffer (aqueous 80% acetonitrile + 5% TFA + 100 mM glycolic acid). Phosphopeptide-enrichment was performed using Zr-IMAC HP magnetic beads (ReSynBio) as described (30). Briefly, 20 µL of Zr-IMAC HP beads were equilibrated twice with Zr-IMAC loading buffer. The equilibrated beads were then incubated with the peptides in Zr-IMAC loading buffer at room temperature for 30 min while gently shaking. The depleted sample was retained for a second round of enrichment, and the Zr-IMAC beads bound with phosphopeptides were washed using wash buffer 1 (aqueous 80% acetonitrile + 1% TFA) and wash buffer 2 (aqueous 20% acetonitrile + 0.2% TFA). Samples were incubated twice for 10 min with elution buffer (aqueous 40% acetonitrile + 2% NH_4_OH) to elute the phosphopeptides from the Zr-IMAC beads. To maximize the enrichment yield, the depleted samples were subjected to a second round of the enrichment protocol. The eluates of both rounds of enrichment were pooled, acidified, and dried. The resulting phosphopeptides were desalted and cleaned up using 200 µL STAGE-tips (31) and then dried. After reconstituting the phosphopeptides in MS loading buffer (aqueous 0.1% FA and 2% ACN), iRT peptides were added to a final concentration of 25 fmol/µL, samples were loaded into autosampler vials and queued for data acquisition.

### LC-MS/MS

#### Liquid chromatography

The chromatographic conditions, including total run duration, gradient length, gradient start and stop B%, flow rate, and the RP-UHPLC column employed, are summarized in Table 1.

**Table 1.** Summary of chromatographic conditions and parameters.

| ***Experiment*** | ***Total run (min)*** | ***Active Gradient (min)*** | ***Active Gradient B%*** | ***Flow rate (nL/min)*** | ***Column*** |
|---|---|---|---|---|---|
| Zr-IMAC-enriched HLA-peptides (ExCID-DDA vs. CID-DDA) | 185 | 92 | 1% to 34% | 150 | 600 mm x 75 µm Aurora FRONTIER XS (IonOpticks) |
| Zr-IMAC-enriched tryptic peptides (DDA library) | 185 | 92 | 1% to 34% | 150 | 600 mm x 75 µm Aurora FRONTIER XS (IonOpticks) |
| Unenriched and Zr-IMAC-enriched tryptic peptides (Zeno SWATH DIA) | 175 | 92 | 1% to 34% | 150 | 150 mm x 75 µm Aurora ELITE XS (IonOpticks) |

#### Tandem mass spectrometry

The parameter sets of MS/MS acquisition, including MS/MS acquisition mode, fragmentation mode, accumulation times, TOF MS, and MS/MS scan ranges, etc., are summarized in Table 2.

**Table 2.**
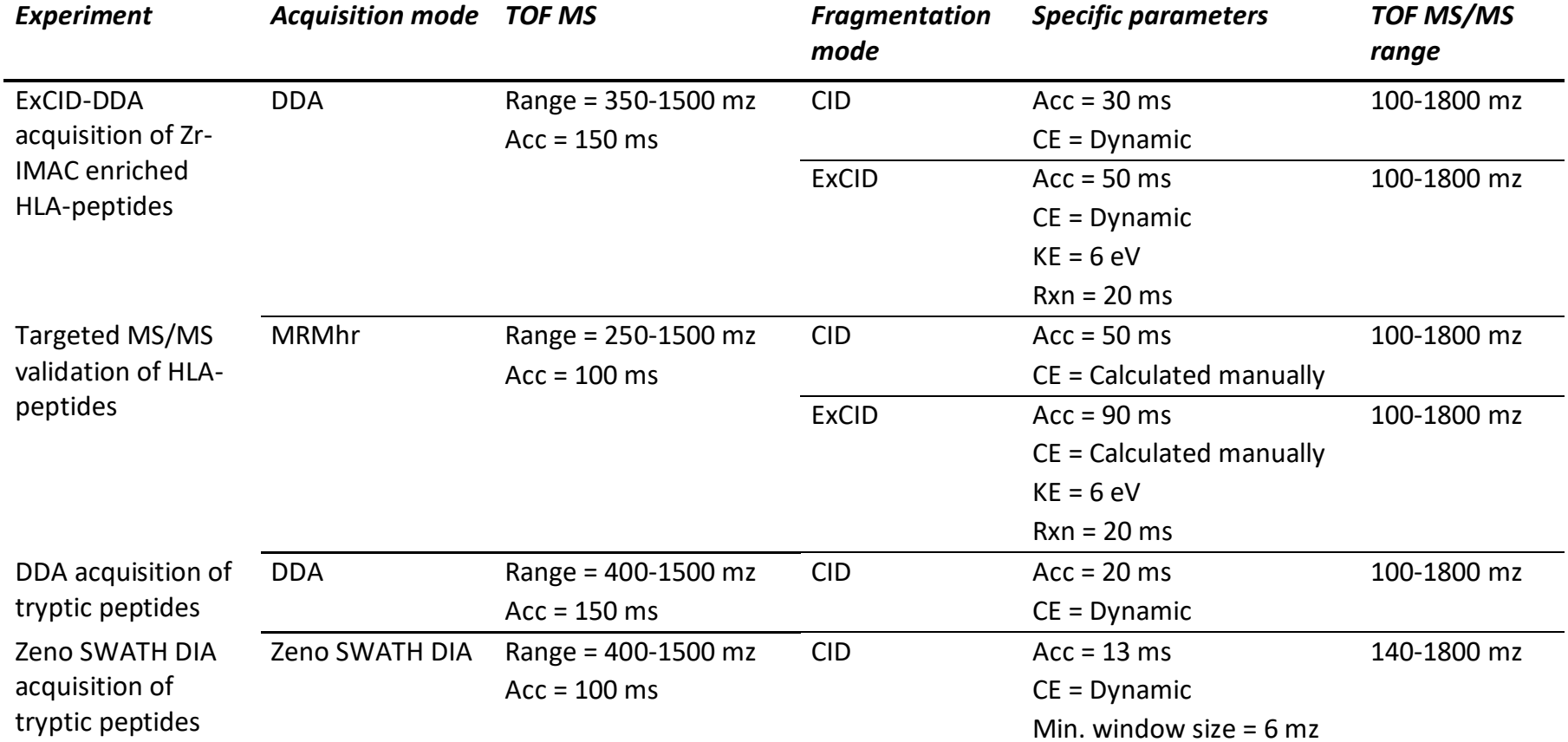
Summary of MS/MS acquisition parameters. DCE: calculated based on SCIEX OS dynamic collision energy formula.

| ***Experiment*** | ***Acquisition mode*** | ***TOF MS*** | ***Fragmentation mode*** | ***Specific parameters*** | ***TOF MS/MS range*** |
|---|---|---|---|---|---|
| ExCID-DDA acquisition of Zr-IMAC enriched HLA-peptides | DDA | Range = 350-1500 mz<br>Acc = 150 ms | CID | Acc = 30 ms<br>CE = Dynamic | 100-1800 mz |
|  |  |  | ExCID | Acc = 50 ms<br>CE = Dynamic<br>KE = 6 eV<br>Rxn = 20 ms | 100-1800 mz |
| Targeted MS/MS validation of HLA-peptides | MRMhr | Range = 250-1500 mz<br>Acc = 100 ms | CID | Acc = 50 ms<br>CE = Calculated manually | 100-1800 mz |
|  |  |  | ExCID | Acc = 90 ms<br>CE = Calculated manually<br>KE = 6 eV<br>Rxn = 20 ms | 100-1800 mz |
| DDA acquisition of tryptic peptides | DDA | Range = 400-1500 mz<br>Acc = 150 ms | CID | Acc = 20 ms<br>CE = Dynamic | 100-1800 mz |
| Zeno SWATH DIA acquisition of tryptic peptides | Zeno SWATH DIA | Range = 400-1500 mz<br>Acc = 100 ms | CID | Acc = 13 ms<br>CE = Dynamic<br>Min. window size = 6 mz | 140-1800 mz |

### Synthetic peptides

Three HLA class I and three HLA class II (six in total) phosphorylated synthetic peptides were synthesized (1-4 mg, >70% purity) by Mimotopes (Mulgrave, Australia). The synthetic phosphopeptide sequences are as follows: YQAAAPVL**pT**PAKVTGKSKKRN, YQAAAPVLTPAKV**pT**GKSKKRN, YQAAAPVLTPAKVTGK**pS**KKRN, QMAL**pT**PVVV, VLL**pS**PVPEL, and KIG**pS**IIFQV.

### Data processing and analysis

DDA and MRMhr files were converted to mzML using msConvertGUI in ProteoWizard 3.0.22189.522363d using vendor-provided peak-picking algorithms to centroid the spectra. DDA files were searched in FragPipe suite 22.0 equipped with MSFragger 4.1 search engine (32–34), ionQuant 1.10.27 for label-free quantification (35), Philosopher 5.1.1 (36), MSBooster 1.2.3 (37), and DIA-NN 1.9 (38). Tables S1 and S2 summarize the search parameters for HLA-peptides and the Zr-IMAC-enriched tryptic library, respectively. Zeno SWATH DIA files were searched in DIA-NN 2.3.1 (38), using an *in-silico* predicted spectral library for the unenriched proteome and the DDA-based spectral library built with FragPipe 22.0 for Zr-IMAC-enriched tryptic peptides. DIA-NN search parameters are summarized in Tables S3 and S4.

#### FASTA databases

The *Homo sapiens* reviewed UniProt protein sequences (SwissProt) were downloaded on 2022.06.02. For searching HLA-peptides, eleven iRT peptide sequences (29), thirteen proteins with bovine sources (common repository of adventitious proteins (39)), and the *Staphylococcus aureus immunoglobulin G-binding protein A* (UniProt accession= P02976) were appended to the database. Overall, the FASTA database contains 20408 targets and an equal number of reverse decoy entries. For tryptic peptide searches, eleven iRT peptide sequences and 48 common contaminants were appended to the UniProt database. Overall, this FASTA database contains 20444 target sequences, with the same number of reverse decoy entries. To generate the unenriched proteomics *in-silico* library in DIA-NN 2.3.1, the decoy sequences were not included in the FASTA database (only 20444 target sequences were included).

#### Differential abundance and gene set overrepresentation analyses

Differentially expressed proteins and their phosphosites (in tryptic datasets) were analyzed using in-house Python and R scripts (40). Briefly, unenriched proteomics DIA-NN output *report.pg_matrix.tsv* and phosphoproteomics DIA-NN output *report.phosphosites_90.tsv* were further processed together in R Studio using the library DEP2 (41). The matrices were filtered to retain only proteins with three valid values in at least one experimental group. Next, the missing values of phosphosites and protein groups were imputed using the quantile regression imputation of left-censored data (QRILC) algorithm. The phosphoproteomics matrix required further normalization; thus, it was processed using the variance-stabilizing normalization (vsn) technique. The unenriched proteomics matrix did not require further normalization. We did not perform any additional normalizations, including correction of phosphosite abundances by their total protein abundance. Differential expression was computed using limma via DEP2, and p-values were adjusted using the *Benjamini-Hochberg* approach; an adjusted p-value less than 0.01 and an absolute Fold Change of 1.5 (|log_2_FC| ≥ 0.58) were considered significant. The significant entries (protein groups and phosphosites) were hierarchically clustered into six clusters. The gene symbols for each cluster were analyzed using EnrichR (42) for gene set overrepresentation analysis; the top six significant KEGG 2026 pathways (sorted by p-value ranking), were recorded for further visualization.

#### Immunopeptide, phosphoimmunopeptide, and phosphosite sequence characterization

HLA-peptide sequences were clustered using the Gibbs Cluster 2.0 (43) web tool with the default settings for ligands of 8-13 amino acids in length. HLA-binding of phosphorylated immunopeptides was predicted using NetMHCPhosPan-1.0 (44). Peptides with an EL_rank below 2% were considered as binders. In cases where a phosphopeptide was predicted to bind to more than one allotype, they were attributed to the allotype with the lowest EL-rank. The relevant peptide cores (9-mers) were visualized as HLA-binding motif logos using Logomaker 0.8.7 (45). For analysis of phosphosites contained within these peptides, tabulated versions of the PhosphoSitePlus (46) and the PhosphoELM (47) databases were downloaded on 2023.12.20. To collapse the phosphopeptides into phosphosites, nested modified peptides were centered on the PTM residue (S, T, or Y). The aligned peptides were mapped back to the source protein sequences, and the ± 7 residues flanking the modification were extracted as phosphosite windows. Sequence logos of these phosphosite windows were generated using Logomaker 0.8.7 (45). To simplify where needed, e.g., in stacked bar plots of modifications, N/Q deamidations, and M Oxidation were referred to as “Extra”.

#### Kinase prediction and Kinome tree analysis

To predict the canonical kinases responsible for the phosphosites detected in the immunopeptidome of Panc1, the data were analyzed using the Kinase Library web tool (25, 26). Each immunopeptide and its predicted HLA-binding preference were mapped back to phosphosites and their predicted kinases. The kinase trees were generated in the CORAL web tool (48). For Kinome trees reflecting the time-course changes of the predicted kinases, the branch color shades and node size represent the number of sites attributed to each kinase. Node colors indicate the time-course protein-level log_2_ fold changes for predicted kinases, with blue indicating down-regulation and red indicating up-regulation, and grey representing no significant changes; kinases that were only detected at the phosphoproteome level are also shown in grey. A separate CORAL plot was generated in which the branch color hue was assigned arbitrarily to differentiate kinase groups. The sequential shades of branch colors and node color represented the number of sites. In addition, node sizes reflected the intensity of each kinase (reported by DIA-NN, ranging from 11.75 to 21.19); kinases detected only in the phosphoproteomics experiment were assigned a value of 5. The phosphosite logos at the immunopeptidomics level (Site^HLA^) and proteomics level (Site^Proteome^) attributed to each kinase group were generated separately and overlaid on this CORAL kinase tree plot.

#### Additional details

The mzML-transformed MRMhr files were processed using the pyOpenMS (49) Python package to extract the MS/MS spectra. In cases where required, MS/MS (MRMhr and DDA) spectra and extracted ion chromatogram (XIC) profiles were inspected and extracted as text using the Explorer tab of SCIEX OS 3.4. For phosphopeptides, a stringent 0.01 FDR was applied in FragPipe searches, and all identifications were manually inspected and confirmed. We downloaded the annotation tables of peptides of interest from the MS-Product web tool (Table S5, specifying the settings) at ProteinProspector (50) and curated them in Excel. The *z*, *z+1*, *z+2*, *c*, *c+1*, and *c+2* product ions are annotated as *z*, *z’*, *z’’*, *c*, *c’*, and *c’’*, respectively. An in-house Python script was used to annotate and plot the MS/MS spectra. The tolerance for product annotation was set to ±25 ppm. The retention time (RT) normalization for the illustrated phosphopeptide XICs was performed in Excel. The observed RT values of the peptides of interest and the iRT peptides from the same runs were extracted. The observed RT values of the iRT peptides were aligned (linearly regressed) to the reference index values as per Table 1 of Escher et al. (29); note that iRT-A has a negative index value (–24.5 min), iRT-B is 0 min, and iRT-L is 100 min. The slopes and intercepts were then used to calculate the normalized retention times for the peptides of interest. We used Python 3.9 (within the Anaconda environment) for data analysis and visualization. The libraries pandas 1.4.2, NumPy 1.21.5, matplotlib 3.5.1, and seaborn 0.11.2 were utilized via JupyterLab 3.3.2. Additional visualizations were created using GraphPad Prism and Adobe Illustrator.

### Data availability

For unenriched C1R-A02 and Panc1 peptides, we used the data we previously stored in the PRIDE (51) repository under the dataset identifier PXD070374. Additionally, the mass spectrometry data for the Zr-IMAC-enriched HLA peptides, phosphoproteomics DDA library, and DIA proteomics/phosphoproteomics analyses have been deposited to the ProteomeXchange Consortium (http://proteomecentral.proteomexchange.org) via the PRIDE partner repository (51) with the dataset identifiers PXD070392, PXD070402, and PXD070548, respectively.

## Results

### ExCID fragmentation enhances the identification of phosphorylated HLA-I and HLA-II-bound immunopeptides

Before investigating the Panc1 phosphoimmunopeptidome, we evaluated the suitability of ExCID for the analysis of phosphorylated immunopeptides using the lymphoblastoid cell line C1R transfected with HLA-A*02:01. C1R-A02 cell pellets were processed to sequentially immunoprecipitate HLA class I and class II complexes, followed by Zr-IMAC-enrichment of the phosphopeptide ligands. Zr-IMAC-enriched immunopeptides were then analyzed by LC-MS/MS using ExCID (KE = 6 eV for 20 ms), as well as CID fragmentation (Figure 1A, Table S6). LC-MS/MS data of unenriched (PXD070374) and enriched samples were searched against the human proteome. Peptides identified in each of HLA class I and class II ligand groups, with and without enrichment, followed expected length distributions, with predominantly 9-mer peptides in HLA class I and 12– to 18-mer peptides in HLA class II HLA-ligandome samples (Figure 1B). The two fragmentation methods demonstrated 40-68% overlap in overall identifications (Figure 1C), while ExCID identified at least a marginally greater number (Figure 1C) and ratio (phosphopeptide / total peptides) of phosphoimmunopeptides (Figure S1A). Furthermore, the charge state distributions (Figure S1B) of peptides characterized with CID and ExCID show comparable proportions of precursor ions (+1 to +5).

**Figure 1.**
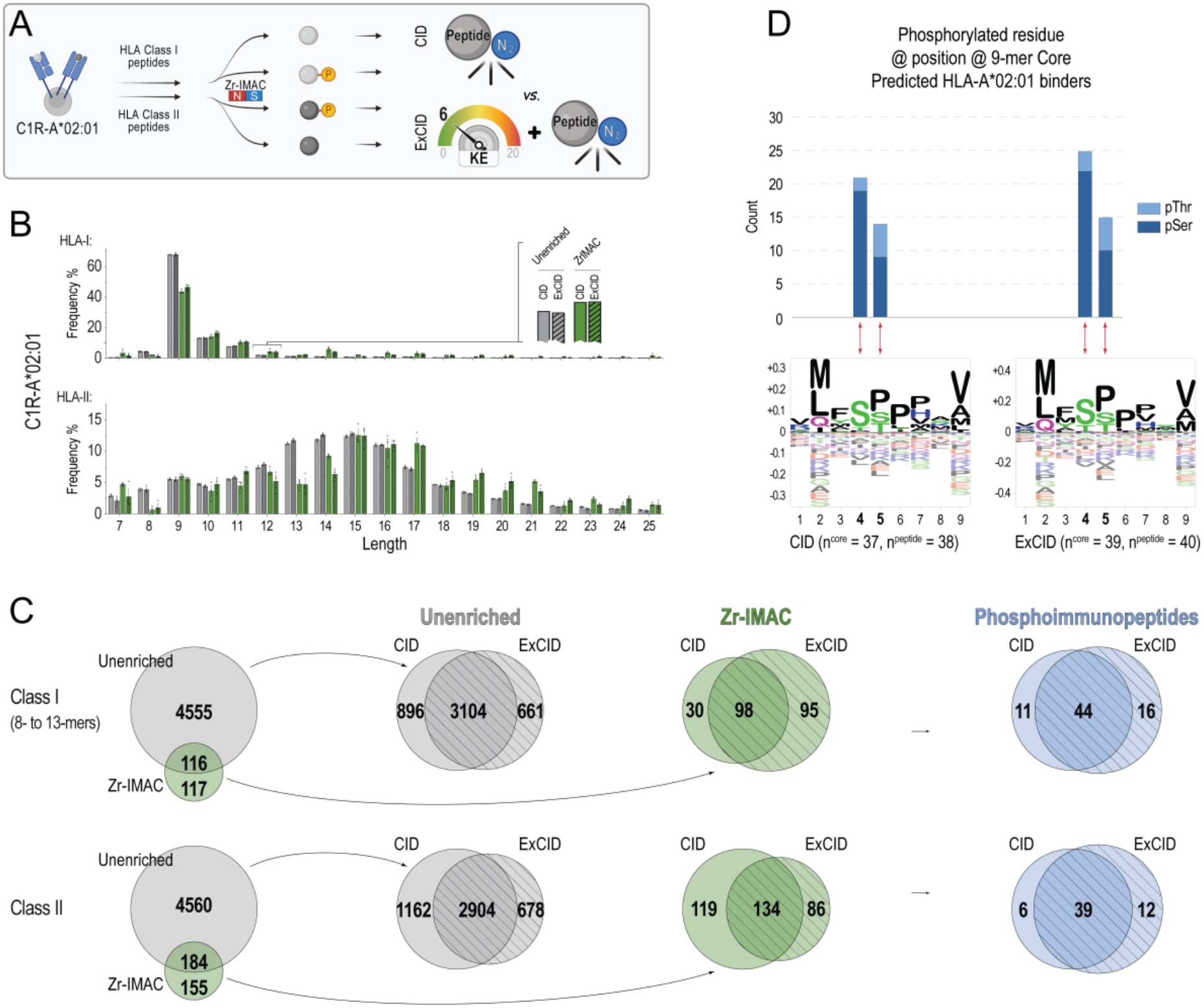
Characterization of Zr-IMAC-enriched phosphoimmunopeptides isolated from the C1R-A02 cell line. **A**) HLA class I and class II HLA-bound immunopeptides were isolated from C1R-A02 cells. Samples were enriched for phosphorylated peptides using Zr-IMAC HP magnetic beads. Subsequently, LC-MS/MS data (3 technical replicates) were acquired for unenriched and phosphoenriched samples, using either CID or ExCID (KE = 6 eV for 20 ms) fragmentation. **B**) The length distributions of the unenriched and phospho-enriched class I (left) and II (right) immunopeptides follow their expected distributions; class I peptides are biased towards nonamers, and class II peptides are biased towards 13– to 15-mers. Zr-IMAC-enriched peptides exhibit a slight bias towards longer peptides, but overall, similar distributions are observed between CID and ExCID identifications. **C**) Venn diagrams demonstrate the overlap (40-68%) in the peptides identified using CID alone or ExCID for peptide fragmentation. Here, grey circles represent peptides identified in unenriched samples, green circles include both modified and unmodified peptides identified in the Zr-IMAC samples, and blue circles indicate only phosphorylated peptides, with 62-68% similarity between phosphoimmunopeptides identified using either fragmentation methods. Note: Only 8– to 13-mer peptides identified in HLA class I samples were included. No further filtering was applied to HLA class II peptides. Grey and green circles contain unique stripped peptide sequences, and blue circles contain unique phosphopeptide sequences. **D**) Almost two-thirds of phosphorylated HLA class I bound peptides identified from C1R-A02 were predicted to be HLA-A*02:01-binders, with core motifs consistent with allotype-specific reference motifs (as found in NetMHCPhosPan-1.0 − see fig. 4 of Refsgaard et al. (44)), indicating there were no sequence biases using either fragmentation strategy. Phosphorylated residues were primarily accommodated at positions 4 and 5 of the 9-mer core of the bound peptide. The number of modified residues (pSer and pThr) are displayed as bar charts above the sequence motifs. Note: Motifs represent the unique 9-mer cores of HLA-A*02:01 predicted binders; number of unique phosphopeptides and 9-mer cores were written under the motifs. Peptides predicted to bind to HLA-B*35:03 (n^CID^=4; n^ExCID^=5), –C*04:01 (n^CID^=4; n^ExCID^=4), and predicted non-binders (n^CID^=9; n^ExCID^=12) were not included in this subplot.

The HLA class I allotype-binding of phosphoimmunopeptides of C1R-A02 cells was analyzed using NetMHCPhosPan-1.0 (44) (Figure 1D and S1C). Of the HLA class I bound phosphoimmunopeptides, 47 of 71 were predicted as HLA-A*02:01 binders (Figure S1C). Additionally, phosphopeptides identified by both CID and ExCID displayed similar sequence characteristics (Figure 1D). Phosphoresidues were primarily accommodated at positions 4 and 5, resulting in a visible enrichment of Ser and Thr at these positions (Figure 1D), which is not observed in the unenriched HLA-A*02:01 binding motif.

### ExCID enables confident phospho-isomer characterization by preserving site-determining information

One of the challenges of studying phosphorylation sites using collisional activation is the neutral loss of the PTM, which hinders site-localization (7). In addition, we observed multiple cases in our dataset where the presence of multiple Ser and Thr residues in the sequence led to several possible localizations for the same peptide. One example was **Y°**QAAAPVL**T°**PAKV**T°**GK**S°**KKRN, an HLA class II bound phosphopeptide derived from the C-Terminus of Keratinocyte-Associated Protein 2 (KRTCAP2_116-136_). This monophosphorylated peptide had one aromatic and three aliphatic sites that could potentially carry the phosphoryl moiety: Y116, T124, T129, and S132. The database search results excluded the possibility of p-Y116, accurately reported p-T124 at normalized retention time (nRT) –3 min, and reported both p-T129 and p-S132 isomers at nRT –4.5 min. The XIC for the quadruply-charged precursor ([M+4H]^4+^) demonstrated only two well-resolved chromatographic peaks at nRT – 4.5 and –3 min (Figure 2A). Thus, it was inferred that only two of the three potential isomers were present.

**Figure 2.**
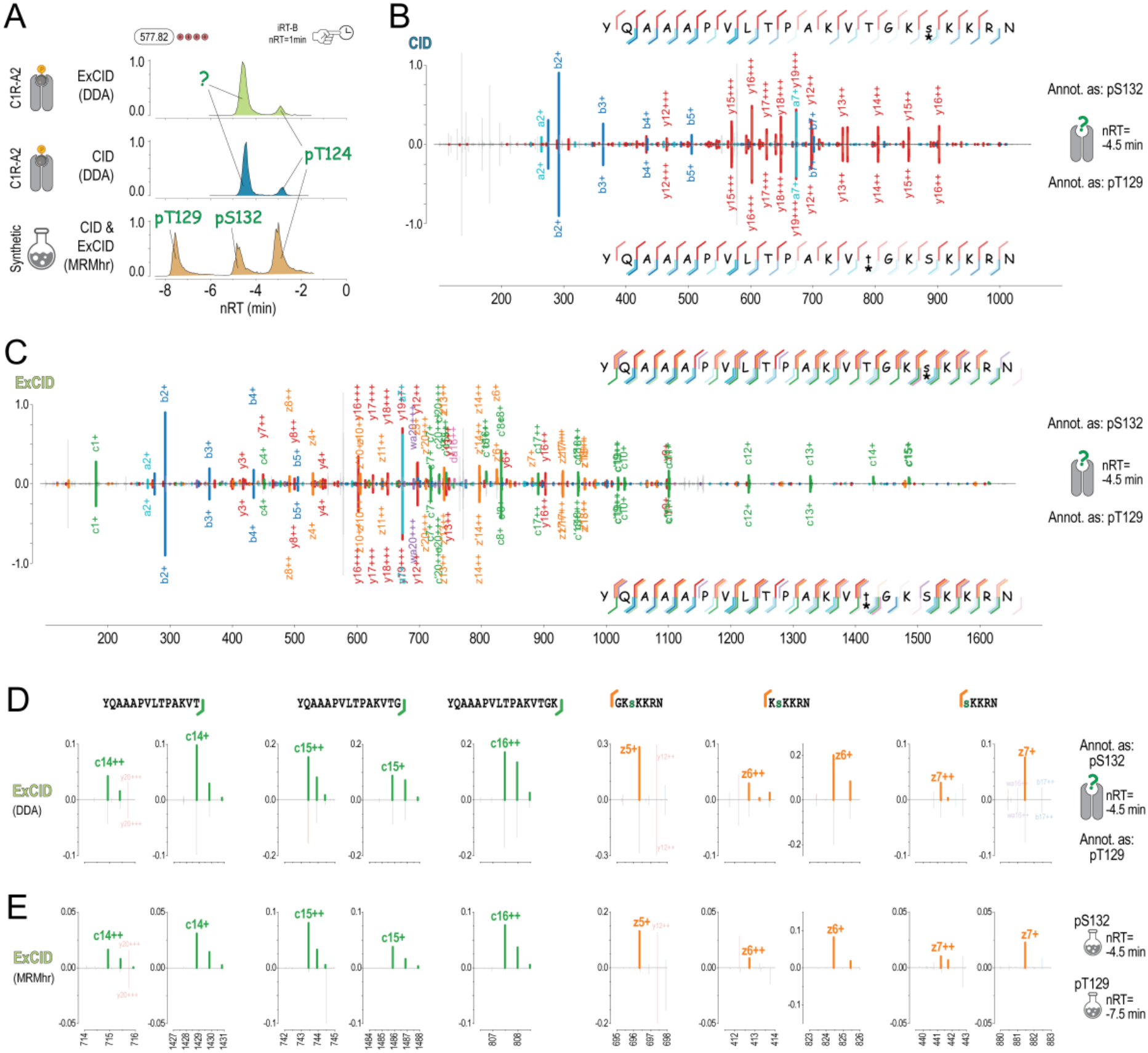
ExCID generated several site-determining MS/MS fragments that helped distinguish phosphoisomers of the HLA-II phosphopeptide YQAAAPVLT°PAKVT°GKS°KKRN (three possible localization sites at aliphatic residues T124, T129, and S132). **A**) TOF-MS XICs of DDA runs (ExCID on top and CID in the middle) of Zr-IMAC-enriched naturally presented HLA-II bound phosphopeptides for this precursor ([M+4H]^4+^ = 577.82 m/z) showed two closely eluting yet well-separated peaks at a normalized retention time (nRT) = approximately –4.5 and –3 min. The smaller peak at nRT = –3 min was confidently identified as the p-T124 isomer. However, the larger peak at nRT = –4.5 min remained ambiguous for the other two isomers (depicted with “**?**” in the figure). The bottom row of panel A illustrates the precursor XICs of the three synthetic phosphoisomers; data for synthetic peptides were acquired in MRMhr mode using both ion activation modes (CID and ExCID). The three synthetic isomers p-T129, p-S132, and p-T124 eluted at nRT approximately –7.5, approximately –4.5, and –3 min, respectively, with well-resolved chromatographic peaks. **B**) The experimental CID spectrum of the phosphoisomer at nRT = –4.5 min was plotted as a mirror plot, annotated as the p-S132 isomer on the + axis, and as the p-T129 isomer on the − axis. As depicted by the sequence ladders, CID failed to distinguish between these two isomers. **C**) The ExCID spectrum (nRT = –4.5 min) was annotated as the two ambiguous isomers. ExCID unambiguously provided discerning fragments in favor of the p-S132 variant. **D**) The ExCID MS/MS mirror plot of the natural isomer at nRT = –4.5 min (panel C) was zoomed onto site-differentiating fragment ions, which irrefutably agreed with p-S132. **E**) The ExCID spectra of the synthetic p-S132 and synthetic p-T129 peptides were plotted against each other and annotated. When zoomed onto the site-differentiating ions, we observed that these fragments are present only in the ExCID spectra of the synthetic p-S132, and are missing from the synthetic p-T129 MS/MS. The remaining spectral comparisons for these phosphoisomers are presented in Figure S2. (Note: Fragments with neutral losses or those below 1% intensity were colored based on the fragment type, but were not annotated. Spectra were zoomed, and intensities are normalized to the highest abundant annotated peak. Peptide sequences are decorated with the observed fragments, displayed as sequence ladders within the corresponding spectra; color saturation corresponds to normalized intensities of the observed ions. The MHC icon represents naturally presented peptides, and the round flask icon represents synthetic peptides. Annot. as = Annotated as.)

We manually interrogated the data to resolve the localization ambiguity of the isomer at nRT –4.5 min. To see which localization better explains this isomer, we annotated the experimental CID and ExCID MS/MS of this ambiguous isomer based on the p-S132 isomer (+ axis) and the p-T129 isomer (− axis). The CID mirror plot (Figure 2B) showed that CID could not distinguish between p-S132 (+ axis) and p-T129 (− axis). In other words, CID fragmentation did not generate any site-informative fragments for this isomer. Meanwhile, the ExCID experimental spectrum (Figure 2C) was best explained when annotated as p-S132 rather than p-T129. This was due to the generation of fragments that still carried the phosphoryl group. Figure 2D displayed these site-determining *c*– and *z*-type ions that were annotated with PTM-bearing fragments of p-S132 (+ axis) and did not match any of the fragment series of p-T129 (− axis).

We then acquired MS/MS data for the synthetic counterparts of these three isomers using identical conditions to further disambiguate the site localizations. The three synthetic isomers elute in well-resolved chromatographic peaks at nRT –3 min (p-T124), approximately –4.5 min (p-S132), and approximately –7.5 min (p-T129) (Figures 2A and S2, bottom XICs). Manual investigation of the spectra for the variant at nRT –3 min (identified as p-T124 by database search) and its synthetic counterpart confirmed the search results (Figure S2D). For nRT –4.5 min, CID fragmentation was unable to discern the isomer in question as either of the localizations (Figures S2B-C, CID mirror plots), whereas ExCID irrefutably matches this isomer to the synthetic p-S132, but not p-T129 (Figures S2B-C, ExCID mirror plots). Finally, the zoomed mirror plots in Figure 2E (synthetic p-S132 on + axis, against synthetic p-T129 on − axis) display that these site-determining *c*/*z*-ions were present and annotated in synthetic p-S132 MS/MS, and were missing from the synthetic p-T129 spectra.

### Phosphoimmunopeptides comprise a small but enrichable portion of the Panc1 immunopeptidome

Panc1 cells were cultured in the absence or presence of IFN-γ to simulate the tumor microenvironment before or after immune activation (Figure 3A) (2, 52). HLA class I bound peptides were isolated and 90% of the material was subjected to Zr-IMAC enrichment (Figure 3A, Table S7), while the remaining 10% was used to generate the unenriched immunopeptidome. We acquired LC-MS/MS data using ExCID (KE = 6 eV for 20 ms) or CID. The peptides identified across the experimental groups followed the anticipated HLA class I bound peptide length distribution, with bias toward 9mers (Figure S3A). IFN-γ increased the overall yield of peptides (grey circles in Figure 3B and grey bars in S3B) (2, 52). Peptide precursors identified with either ExCID or CID displayed a similar charge distribution (Figure S3C). CID and ExCID identified a similar number of peptides (total and phosphopeptides) in Zr-IMAC-enriched groups (green and blue circles in Figure 3B); CID and ExCID agree in 70-74% of phosphoimmunopeptide identifications (blue circles in Figure 3B).

**Figure 3.**
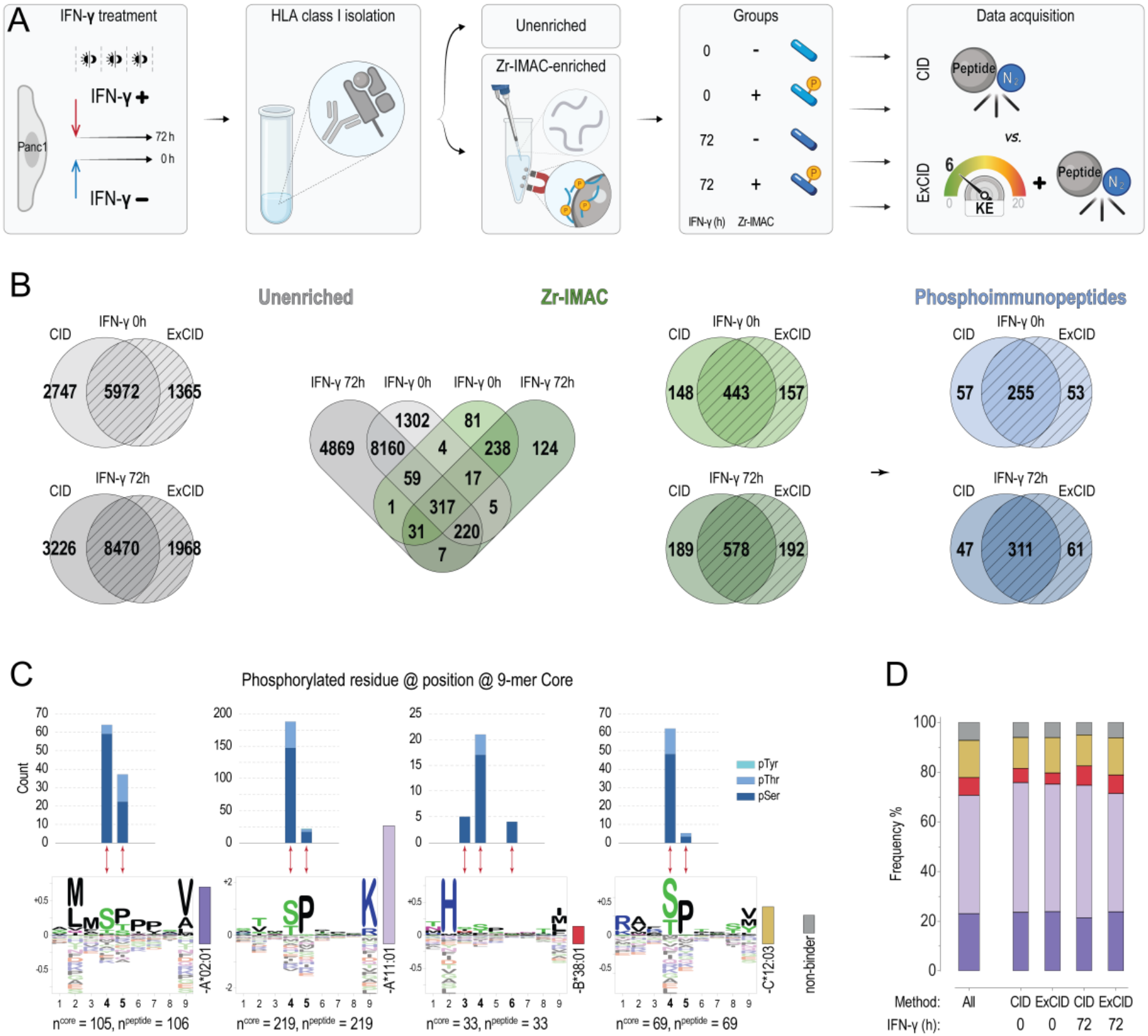
Phosphopeptides contribute to the immunopeptidome of pancreatic cancer. **A**) Panc1 cell line, expressing four HLA class I allotypes HLA-A*02:01, –A*11:01, –B*38:01, and –C*12:03, was cultured in the presence (72 h) or absence (0 h) of IFN-γ. Relatively large pellets containing 1.2 x 10^9^ cells were generated for each condition. The HLA class I bound peptides were isolated, 90% of which were subjected to Zr-IMAC enrichment, followed by LC-MS/MS analysis with CID and ExCID (KE = 6 eV for 20 ms). Data were acquired in 2 technical replicates for each experimental group. **B**) Venn diagrams summarizing the number of peptides identified in each experimental group (IFN-γ^0h^/unenriched, IFN-γ^72h^/unenriched, IFN-γ^0h^/Zr-IMAC-enriched, and IFN-γ^72h^/Zr-IMAC-enriched) and fragmentation modes (CID vs. ExCID). Grey areas represent unenriched samples. Green areas include unique stripped sequences of both modified and unmodified peptides identified in the Zr-IMAC samples. Blue circles indicate only unique phosphorylated peptides, with 70-74% overlap between fragmentation methods to identify phosphoimmunopeptides. Note: only peptides within the length restriction of HLA class I (8-13mers) were included in these Venn diagrams. **C**) Across all the conditions, 456 mono-phosphorylated Panc1 HLA-bound peptides were identified. 93% of these phosphoimmunopeptides were predicted to bind at least one of the HLA-I allotypes expressed in Panc1, where core motifs were consistent with allotype-specific reference motifs (as found in NetMHCPhosPan-1.0 − see fig. 4 of Refsgaard et al. (44)). Bar charts show the number of phosphoresidues (pSer, pThr, and pTyr) in the primary accommodating positions for each motif. **D**) The frequency of phosphoimmunopeptides predicted as binders in each experimental group was not affected by IFN-γ treatment or the choice of fragmentation mode. (Frequency % = part of total count in %; Bars represent mean and error bars show ± standard error of the mean (SEM); unique refers to the number of non-redundant stripped peptide sequences).

Overall, 456 monophosphorylated peptides (8– to 13-mers) were identified from 388 source proteins in the Panc1 immunopeptidome using Zr-IMAC enrichment (CID + ExCID) (Table S7). These source antigens also contributed 1023 non-phosphorylated immunopeptides. Of the 456 phosphoimmunopeptides, 427 (93%) were predicted (using NetMHCPhosPan-1.0 (44)) to bind at least one of the HLA allotypes expressed in Panc1, with sequence motifs (Figure 3C) consistent with the reference allotype motifs (as found in NetMHCPhosPan-1.0 − see fig. 4 of Refsgaard et al. (44)), and CID and ExCID identified a similar distribution of predicted binders across the experimental groups (Figure 3D). Phosphorylated residues were predominantly accommodated at positions 4 and 5 of the ligands of HLA-A*02:01, HLA-A*11:01, and HLA-C*12:03 allotypes. Meanwhile, the motif of HLA-B*38:01-predicted binders indicates that position 4 is the primary, and positions 3 and 6 are the secondary accommodating positions of the phosphoresidue (Figure 3C). All peptides (unmodified + phosphorylated) derived from proteins identified as sources of phosphoimmunopeptides showed a 65% overlap before and after IFN-γ treatment (Figure S3D, left Venn diagram). When this analysis was restricted to phosphoimmunopeptides derived from these same source proteins, the overlap increased modestly to 75% (Figure S3D, right Venn diagram).

**Figure 4.**
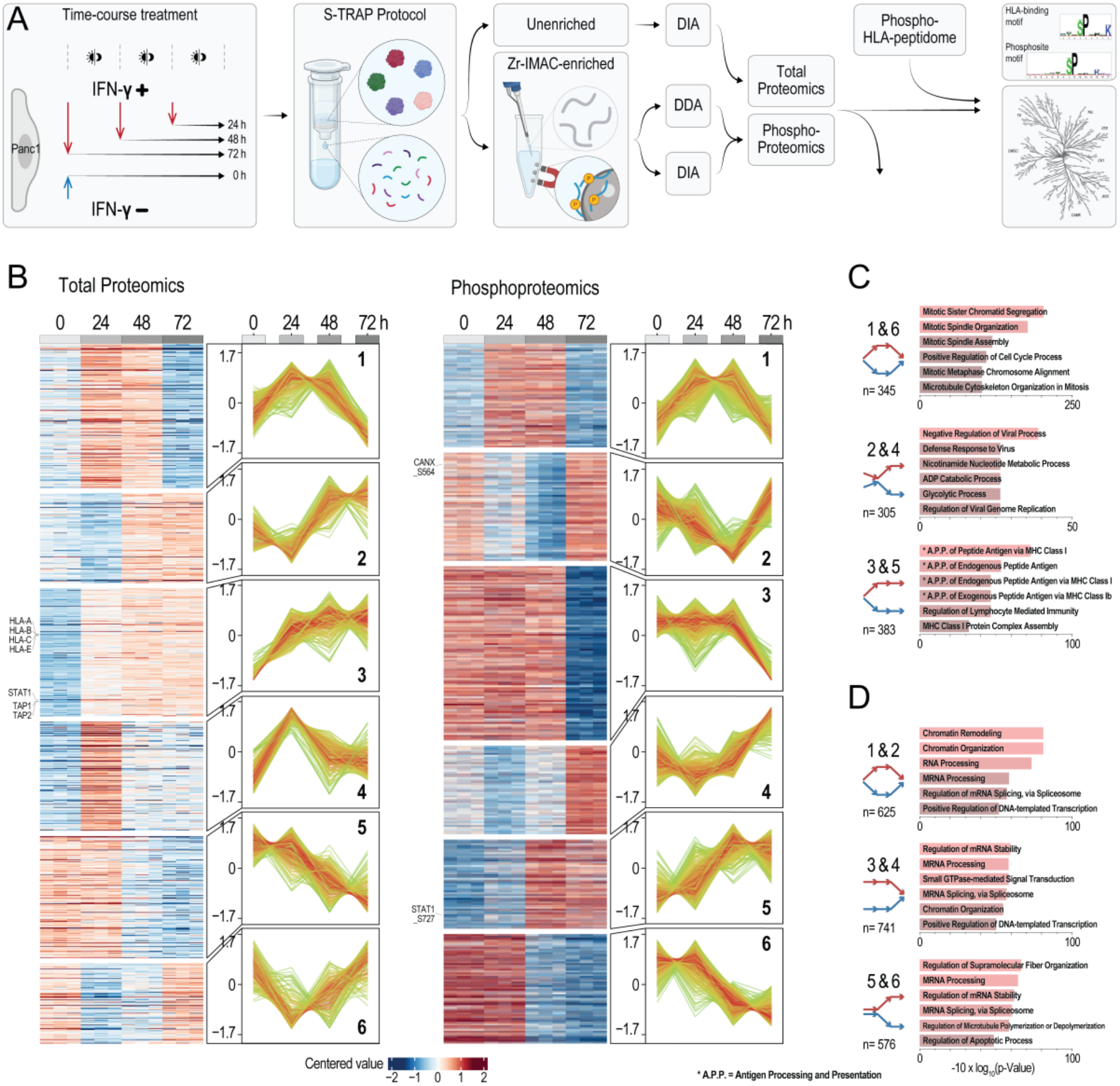
IFN-ɶ dynamically modulates the proteome and phosphoproteome of Panc1 cells. **A**) Panc1 was treated with IFN-γ in a time-course over 72 h. The diagram demonstrates the workflow on which basis we analyzed the proteomics and phosphoproteomics samples. Proteomics and phosphoproteomics data, acquired from 3 biological replicates, were integrated with the phosphoimmunopeptidome data to compare HLA-binding and phosphosite sequence characteristics, as well as to analyze kinase expression profiles. **B**) Heatmaps summarizing the differentially expressed proteins and phosphosites of Panc1 over the IFN-γ time-course treatment. Proteins and phosphosites are hierarchically clustered (numbers 1 to 6 inside the profile plots box) based on their time-course expression profile. **C** and **D**) Time clusters of each heatmap were paired based on having similar temporal responses but in opposite directions, as shown to the left of the bar charts. Gene sets of these temporally co-regulated proteins (**C**) and phosphosites (**D**) were analyzed for overrepresentation of Gene Ontology (Biological Processes) and Reactome pathways (Figure S6C-D) via EnrichR (42). Overrepresented terms are ranked based on adjusted p-values calculated in EnrichR.

Furthermore, these source proteins show similar overrepresentation of Reactome pathways with and without IFN-γ, with cell cycle-related terms ranking first in both states (Figure S3E). Forty-four of the Panc1 source proteins (Figure S3E and Table S7) were involved in cell cycle control and regulation of mitotic events and were presented by 56 phosphoimmunopeptides and an additional 130 non-phosphorylated HLA-bound peptides (8– to 14-mer). These cell cycle regulators included kinases, such as CDK4, CDK11B, PLK4, and BUB1, centrosome-related proteins including PCNT, CENPC, CEP164, and CEP290, and other cell cycle checkpoint regulators, e.g., CDC25B, CDC25C, CDCA8, and ANAPC1. Of note, some of these source proteins, including CDK4, BUB1, and PLK1, were associated with pancreatic cancer (53, 54). In addition, we identified phosphoimmunopeptides in the Panc1 cell line, whose source proteins were members of signaling pathways that play key roles in PDAC pathogenesis. This includes constituents of Hippo pathway (LATS1, YAP1, and WWTR1) and PI3K/Akt/mTOR axis members and interactors (IRS1, IRS2, ULK1, AKT1S1, FOXO3, and PIK3C3) (55). Of note, simple observation of these sites in a cancer cell line does not automatically justify them as cancer-associated.

### Comparing phosphoimmunopeptidome with the previous literature

We ended our characterization by comparing C1R-A02 and Panc1 phosphopeptides to the ensemble of phosphoimmunopeptides that were previously reported in the literature (Figure S4) (4–6, 11, 17, 56–60). 90 (70%) of the C1R-A02 and 332 (72%) of Panc1 phosphoimmunopeptides have not been reported in these studies (Figure S4A) (4–6, 11, 17, 56–60); Figure S4B shows the number of phosphoimmunopeptides across each study, and Figure S4C illustrates their HLA-allotype assignment across the said literature. Similar to previous reports (61), pSer and pThr accounted for the majority of the identified phosphorylated residues confidently assigned to peptides in C1R-A02 and Panc1 immunopeptidomes; pSer and pThr account for 91% and 8%, respectively, of HLA class I phosphopeptides across the literature (Figure S4D). In HLA class I-bound peptides detected in C1R-A02 and Panc1 samples, ∼80% were localized on Ser and ∼20% on Thr (Tables S6 and S7). Similarly, of the 58 phosphorylation events identified in HLA class II-bound peptides in C1R-A02 cells, ∼80% and ∼15% were localized to Ser and Thr residues, respectively (Table S6). Only ∼5% (3 peptides) of phosphopeptides were confidently assigned to carry a pTyr; namely, AGGGGGGG**pY**GGSSAGY (ARID1B_433-448_@Y441), SPTNNTV**pY**ASVTHSNR (SLAMF6_278-293_@Y285), and NKIEKI**pY**IMKADTVIV (TNFRSF8_512-527_@Y518). Only one HLA class I-bound peptide with a pTyr residue was identified in the Panc1 immunopeptidome, STAA**pY**QPIK, which was derived from RecQ-like DNA Helicase BLM (BLM_580-588_@Y584) and exhibited sequence characteristics consistent with the HLA-A*11:01 binding motif. It is also noteworthy that, as Figure S4E demonstrates, that for the majority of the literature phosphopeptides (across peptide-allotype pairs), phosphoresidues predominantly occupy the solvent-exposed residues (positions 4, 5, 6, and 8).

Figure S5 shows the XICs and MS/MS evidence of three example phosphorylated HLA-A*02:01-restricted peptides, compared with their synthetic counterparts. Q**M**AL**pT**PVVV (oxidized Met2) was derived from Cyclin-Dependent Kinase 4 (CDK4_168-176_@T172) and was isolated from both Panc1 and C1R-A02 cells (Figure S5A). VLL**pS**PVPEL (Figure S5B) was also detected in both Panc1 and C1R-A02 immunopeptidomes. This peptide is derived from Anaphase-Promoting Complex subunit 1 (ANAPC1_552-560_@S555; PSP group ID 455832). KIG**pS**IIFQV, derived from poly-(adenosine diphosphate-ribose) polymerase 14 (PARP14_1223-1231_@S1226) (Figure S5C) was only found in C1R-A02 cells, and was one of the peptides bearing a phosphosite that had not previously been annotated in PhosphoSitePlus and Phos-ELM databases (Table S6).

### IFN-ɶ induced changes in the proteome and phosphoproteome of Panc1

We identified 8917 proteins in the Panc1 proteome, with 8684, 8811, 8536, and 8394 proteins found in untreated (0 h) samples, and after 24, 48, and 72 h of IFN-γ treatment, respectively. The phosphoproteomics DDA-based spectral library contained 6677 proteins, of which 3414 had at least one phosphopeptide. Overall, this library contained 50171 peptides, 13822 of which were phosphopeptides from 10665 phosphosites (10649 unique site-window sequences). Using our library-based DIA phosphoproteomics, we detected 8521 phosphosites (site-localization confidence ≥ 0.9) collectively; 7242, 7288, 6812, and 6359 sites were identified across the treatment time points. Figures S6A and S6B represent the normalization plots (before and after applying the vsn technique) and the imputation plots. 1033 protein groups and 2333 phosphosites across 1340 proteins were significantly differentially abundant (Figure 4B and Table S8).

Applying hierarchical clustering (n = 6 clusters) to the differentially abundant proteins and phosphosites reveals temporal patterns of regulation in response to IFN-γ treatment (Figure 4B). To functionally interpret co-regulated species, gene sets of pairs of clusters with similar temporal patterns but opposite directions were combined and analyzed in EnrichR for Gene Ontology (Biological Processes) (Figure 4C-D) and pathway overrepresentation (Reactome) (Figure S6C-D). As expected, members of IFN-γ signaling, e.g., signal transducer and activator of transcription 1 (STAT1) and the antigen processing and presentation machinery (APPM), such as HLA-A, –B, –C, transporter associated with antigen processing 1 (TAP1), and TAP2, were induced in the first 24 h (early) of the IFN-γ treatment and remained overexpressed until the endpoint. However, only two proteins associated with HLA class I antigen presentation, namely Calnexin and STAT1, showed differentially expressed phosphosites (Table S8); yet, the protein level of Calnexin did not change significantly. The S564 of Calnexin (CANX @S564, PSP site ID: 456360), which was continuously downregulated over the course of treatment, is regulated by PLK1 and is said to alter protein-protein interactions of Calnexin (46). The S727 of STAT1 (STAT1 @S727, PSP site ID: 447753), on the other hand, was consistently upregulated over the IFN-γ time course. This phosphosite is regulated by a few key kinases, including CDK8, and regulates STAT1 interactions and gene transcription across diverse biological functions, such as cell cycle, inflammatory response, and apoptosis (46).

### Phosphosites are manifested in the immunopeptidome when the kinase and HLA binding motifs converge

Alpizar et al. (17) demonstrated the basis on which phosphoimmunopeptides are presented by HLA-B*40, –B*27, –B*39, and –B*07 allotypes; however, their analysis was limited to the immunopeptidome data alone. We combined the immunopeptidome-level (Table S7) and phosphoproteome-level (Table S9) phosphosite data (Table S10). In total, we detected 3527 proteins with phosphorylation events, of which 113 proteins were identified solely via HLA-bound phosphopeptide(s) and 284 proteins were detected at both proteome and HLA-peptidome phosphosite levels (Figure 5A and Table S11). These 397 (284+113) proteins carried a total of 2269 phosphosites, of which 1813 sites were unique to the phosphoproteome, 303 were unique to the phosphoimmunopeptidome, and 153 were found at both levels (Figure 5B).

**Figure 5.**
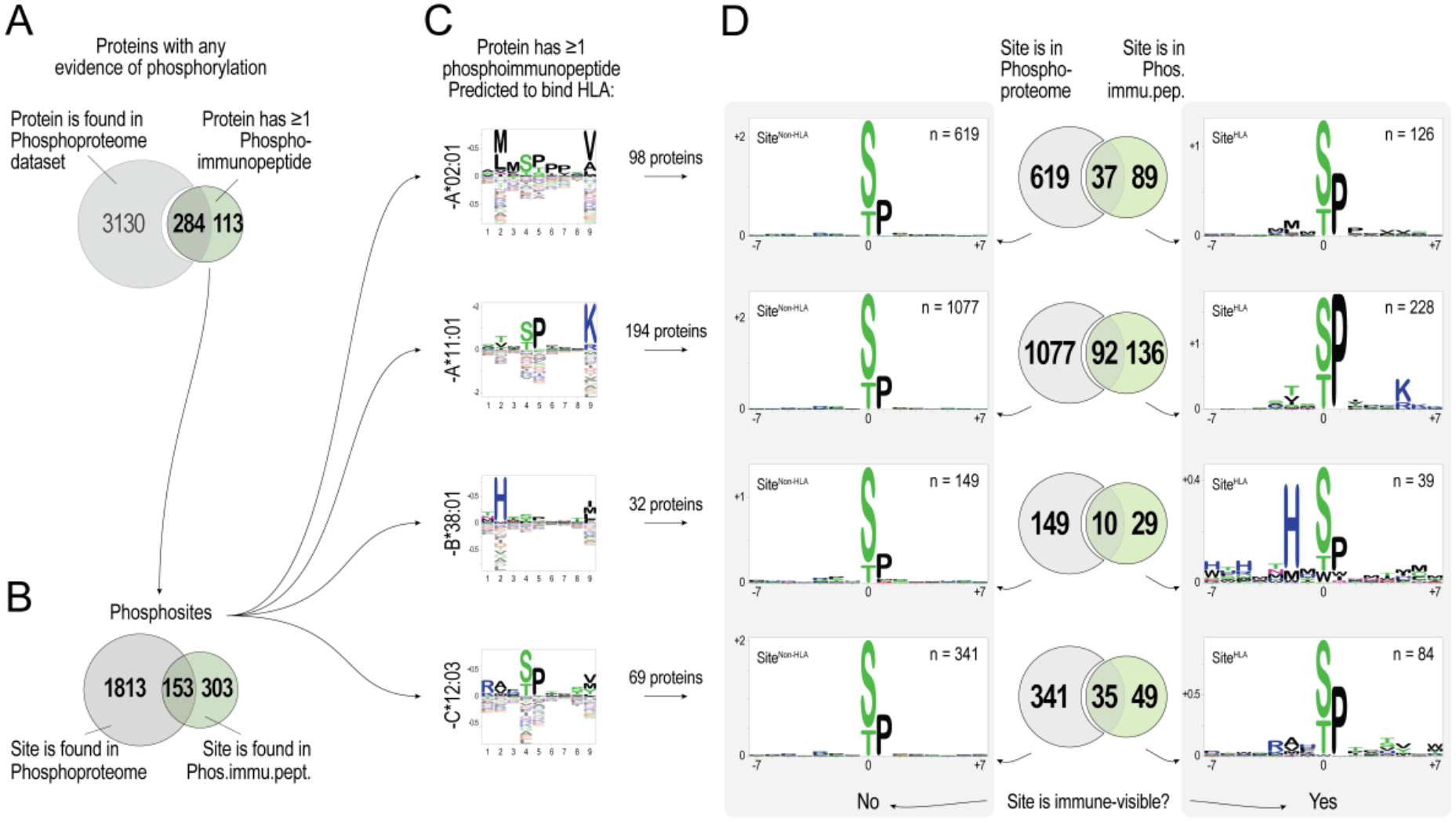
Phosphosites are manifested in the immunopeptidome when the kinase and HLA-binding motifs agree. **A**) Overlap of all phosphoproteins, with 3130 proteins having phosphosites only identified via the proteomics assay, 113 having phosphosites only identified in the phosphoimmunopeptidome (Phos.immu.pept.), and 284 having both types of sites. **B**) These 397 (284+113) immune-visible phosphoproteins had 2269 phosphosites in total, of which 1813 were only detected at the proteomics level, 303 were only identified via immunopeptidomics analysis, and 153 were found at both levels. **C**) The 397 proteins (encompassing 2269 sites) were separated into four groups, based on having at least one phosphopeptide predicted to bind Panc1 HLA class I allotypes. **D**) Of the 2269 sites, 745 sites were from proteins that had –A*02:01 phosphopeptides, 1305 were from proteins that had –A*11:01 phosphopeptides, 188 sites were from proteins that had –B*38:01 phosphopeptides, and 425 sites were from proteins that had –C*12:03-bound phosphopeptides (Note that a subset of proteins was placed in more than one motif). In each Venn diagram, the green circle is the set of phosphosites that are immune-visible. The phosphosite window (pSer/pThr ± 7 aa) motifs generated from these immune-visible sites (Site^HLA^) resemble the corresponding HLA-binding motif. On the other hand, those phosphosites with no immunopeptidome evidence (Site^Non-HLA^) are represented by the grey subsets (grey region, after removing the green-conjoint region), showing only a generic kinase motif, with no resemblance to the HLA motifs.

We attempted to determine the sequence characteristics that drive a phosphosite to be immune-visible, i.e., to be presented in the immunopeptidome via phosphopeptide(s). Thus, the 397 (284+113) proteins that contained at least one phosphoimmunopeptide were stratified into four subgroups based on HLA-allotype binding predictions (Figure 5C). Overall, 98 proteins had at least one phosphopeptide predicted to bind to HLA-A*02:01; these proteins carried 745 phosphosites, of which 126 were immune-visible by phosphopeptides found in the immunopeptidome (Figure 5D). In addition, 194 proteins had at least one phosphopeptide predicted to bind HLA-A*11:01; this group of proteins carried 1305 sites, of which 228 were immune-visible (Figure 5D). 32 of the source proteins had phosphoimmunopeptides predicted to bind HLA-B*38:01. These proteins carried 188 sites, 39 of which were represented by peptides found in the immunopeptidome (Figure 5D). Finally, 69 proteins contained phosphopeptides that were predicted to bind HLA-C*12:03 and 84 of the 425 phosphosites observed in this group of proteins were immune-visible (Figure 5D). We observed that within each of these groups of proteins, those phosphosites that were not represented by a phosphorylated immunopeptide (Site^Non-HLA^, Figure 5D, left motifs) showed only a generic phosphosite window and lacked appropriate HLA-binding characteristics. On the other hand, within each group, the immune-visible phosphosites (Site^HLA^) exhibited the sequence characteristics of their corresponding group’s HLA-binding pattern embedded within the phosphosite motif. In other words, they have overlapping HLA-binding and kinase recognition motifs.

### Activity of different kinase families is relayed to the immune system via the immunopeptidome in an allotype-dependent fashion

We further increased the granularity of our analysis to the kinase-HLA-allotype level and expanded by predicting kinases for all Site^HLA^ and all Site^Proteome^. Using the Kinase Library tool (25, 26), we predicted the canonical kinases that were likely responsible for the phosphosites we identified within the phosphoimmunopeptidome (Site^HLA^; n = 435) of Panc1 cells. The likelihood of associating 304 kinases from 14 kinase groups was predicted for Site^HLA^. Only 203 of the 304 predicted kinases were detected at the proteome and/or phosphoproteome level in Panc1 cells. 202 of these kinases belong to 10 Ser/Thr kinase groups. Only one of the 203 (TNK2 from ACK family) is a Tyr Kinase (Table S11); TNK2 was predicted to be responsible for (BLM_580-588_@Y584), which was detected via the HLA-A*11:01-restricted peptide STAA**pY**QPIK. 100 of the 202 Ser/Thr kinases were significantly differentially abundant at the protein level in response to IFN-γ treatment. Figure 6A demonstrates these 203 kinases during the IFN-γ treatment time-course.

**Figure 6.**
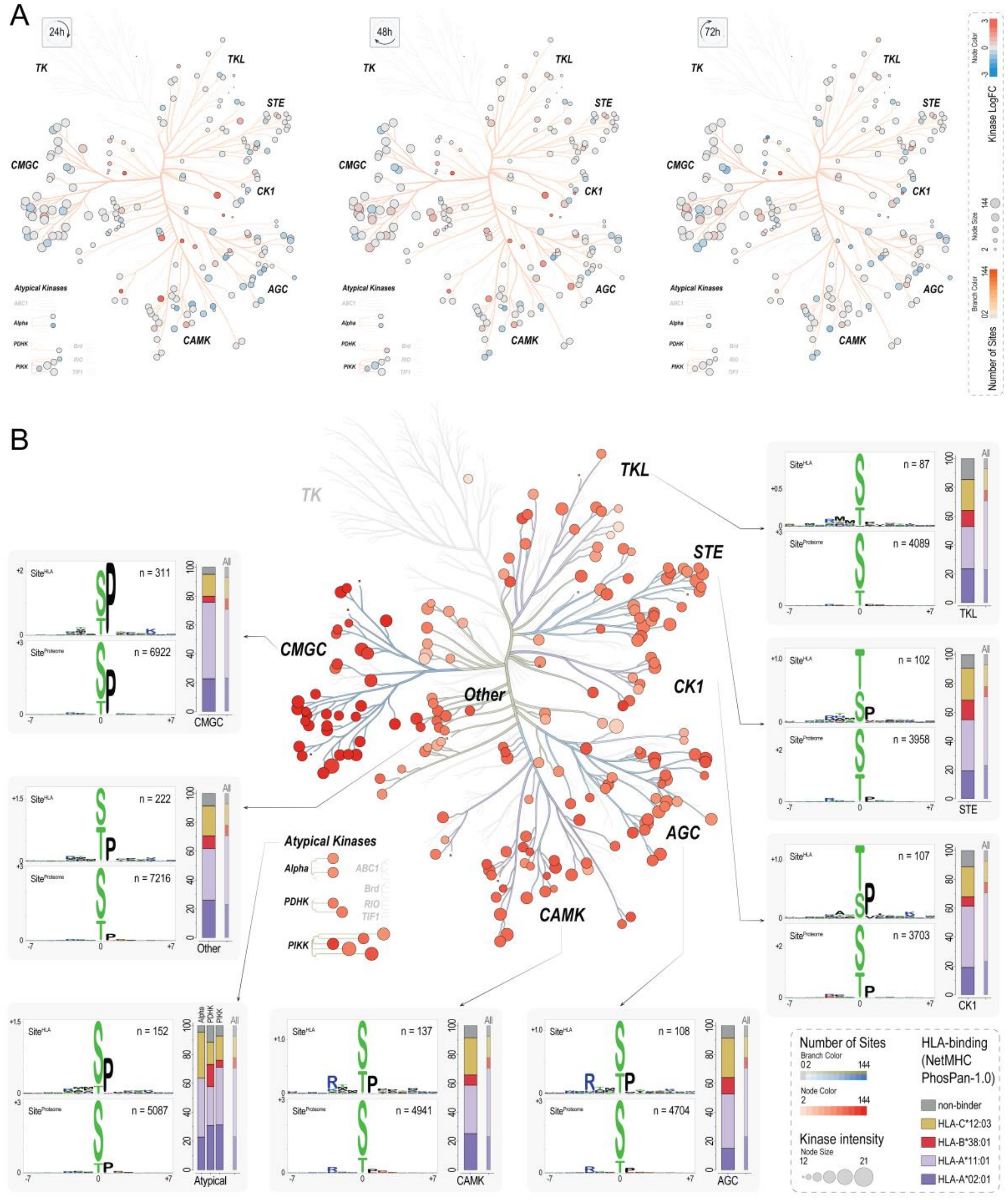
The activity of kinases is relayed to the immune system in an HLA-allotype-specific manner. 203 kinases with evidence of expression at Proteomic and/or phosphoproteomic levels were predicted to be responsible for the phosphosites detected in the phosphoimmunopeptidome of Panc1 cells. **A**) 100 of 203 kinases were differentially expressed in response to IFN-γ. Kinome trees (48) portray differential expression of these kinases at 24 h, 48 h, and 72 h time points. Node sizes and branch color shades represent the number of Site^HLA^ associated with each kinase. Node color indicates the log_2_ fold-change of each kinase at the given time point compared to the untreated group (left to tight: 24h_vs_0h, 48h_vs_0h, and 72h_vs_0h); the 102 kinases without differential expression are shown in grey. **B**) Comparing the Site^HLA^ and Site^Proteome^ motifs of each kinase group and the relative ratio of predicted HLA-binding preference of the corresponding peptides showed the differences in propensity of kinase groups to contribute phosphosites to the peptidome of each HLA-allotype. (Site^HLA^ = phosphosites detected at immunopeptidome level. Site^Proteome^ = phosphosites detected at the phosphoproteome level. Brach color hue is arbitrary for differentiating corresponding kinase groups. Branch color shades and node color shades = the number of sites. Node size = proteomic-level intensity reported by DIA-NN (between 12 and 21); for kinases with evidence only at phosphoproteome level, this value was set to 5. The stacked bar charts adjacent to the motifs show the relative binding preferences of the corresponding immunopeptides; “All” = the overall predicted HLA-binding preference of all the phosphoimmunopeptides, adapted from Figure 3E).

Phosphosites discovered at the proteomics level (Site^Proteome^; n = 10649) were also analyzed in a similar fashion (Table S12). A total of 381 kinases from 36 kinase groups were predicted for these Site^Proteome^. 231 of these 381 kinases, across 25 kinase groups, were detected at the proteome and/or phosphoproteome level in Panc1 cells. Of 231, 202 were Ser/Thr kinases, predicted to collectively account for 10303 of the sites (Table S12). TNK2, the only Tyr kinase that was predicted for the only Tyr site in Panc1 phosphoimmunopeptidome, was predicted for 14 of the phosphotyrosine sites in Panc1 phosphoproteome.

We further analyzed the 203 kinases that were responsible for phosphosites at both proteome (Site^Proteome^) and immunopeptidome (Site^HLA^) levels. We observed that kinase groups showed different tendencies to contribute phosphopeptides to HLA-allotypes expressed in Panc1 (Figure 6B, bar charts next to each phosphosite motif pair). These differences in predicted HLA-binding propensities were also reflected in the corresponding Site^HLA^ motifs, and, more importantly, were absent from Site^Proteome^ motifs. For instance, the CMGC kinase group is responsible for 311 Site^HLA^ detected via 330 phosphoimmunopeptides. 53% of these phosphoimmunopeptides (175 of 330) were predicted as HLA-A*11:01 binders. The Site^HLA^ motif of the CMGC group shows a strong enrichment of Lys in its position +5. The HLA-binding motif of HLA-A*11:01-predicted binders (Figure 3D) also demonstrated a 5-residue distance between the dominant phosphoresidue position (P4) and the Lys at the PΩ of the motif. Notably, CMGC comprises 36 kinases expressed in Panc1, including 14 from the CDK family, 4 from the ERK MAPK family, 4 from the p38 MAPK family, and 2 from the JNK MAPK family.

## Discussion

Protein phosphorylation dynamically orchestrates key cellular functions such as metabolism, protein synthesis, and cell-cycle regulation (62–64). More than 300 kinases are characterized within the human genome (25). The fidelity of phosphorylation events is tightly regulated by kinase-substrate specificity, which is governed by preferences for certain amino acid residues adjacent to the phosphosite (25, 26), and further dictated by the spatial and temporal control of the kinases and their substrates (25, 26, 64). This specificity and the mechanistic relevance of cancer-associated signalling events made targeted kinase inhibitors a particularly interesting therapeutic approach (65). Peptides derived from a variety of source antigen categories, including tumor-specific mutations, tumor-associated and non-canonical antigens (66), are frequently detected in tumor specimens and cancer cells, and are thus explored as options for immunotherapeutic design (1, 2). In a similar fashion, phosphorylated immunopeptides derived from aberrant or oncogenic signaling events can be exploited to help T cells recognize transformed self (4, 67). Earlier works from Hunt and Engelhardt pioneered the identification and immunological characterization of phosphorylated HLA-bound peptides (61, 68), demonstrating that TAP-dependent transport is the canonical pathway for these phosphorylated species to be presented (61). Several studies have since explored the phosphoimmunopeptidome (4–6, 11, 17, 56–59) and demonstrated immunogenicity and antitumor efficacy of phosphopeptides, from *in vitro* and animal models (4, 5, 56, 57, 61) through to clinical trials (5). For instance, Cobbold *et al*. (4) demonstrated that healthy individuals possess pre-existing central memory T cells against phosphoimmunopeptides isolated from eight hematological malignancies expressing HLA-A*02:01 and HLA-B*07:02, and this cellular immunity was transferable to leukemia patients (4). A recent review of the Hunt laboratories’ contributions includes a catalog of approximately 1870 phosphopeptides discovered within the immunopeptidome across numerous projects (60). In our present work, we confidently characterized 456 phosphoimmunopeptides from the pancreatic cancer cell line Panc1, with more than 70% of these having not been reported previously in the literature (4–6, 11, 17, 56–60).

Mahoney et al. (60) discussed *ad nauseam* some technical difficulties, e.g., in sample preparation, for phosphoimmunopeptide analysis. Furthermore, while collisional fragmentation is indispensable in routine peptidomics and proteomics studies, it has some limitations in handling labile PTMs (7). Since phosphorylation sites are kinase-specific, accurate site localization of the phosphorylated residue should not be overlooked. This speaks to the need for LC-MS/MS workflows that are alternatives to conventional CID (7). Here, we first demonstrated that our optimized ExCID workflow (21), also performs well in phosphoimmunopeptide characterization. Using this strategy, structural isomeric phosphopeptides could be distinguished with confident site-localizations, within an untargeted discovery immunopeptidomics assay. As we (21) and other groups (14, 23, 69, 70) demonstrated, supplementing the ExD reaction with collisional activation can have advantages such as saving valuable cycle time, consuming the unfragmented precursor, increasing the sequence coverage compared to ExD alone, and in providing complementary *c*/*z*-type fragments, increasing confidence of peptide identifications and phosphorylation site localization compared to CID (14, 69, 70).

Having established our phosphoimmunopeptidome analysis workflow, we isolated and enriched phosphorylated immunopeptides from the pancreatic cancer cell line Panc1 and analyzed them by incorporating ExCID fragmentation. Furthermore, we identified immune-visible phosphosites, presented in Panc1 immunopeptidome, derived from potentially cancer-associated signalling pathways, such as cell cycle checkpoint regulators, mitosis control, centrosome proteins, as well as signaling proteins implicated in PDAC pathogenesis. An example is CDK4, which is known to drive cell cycle progression (G1 to S) due to common loss-of-function mutations in tumor suppressor genes p53 and CDKN2A in PDAC cells (71, 72). We detected pThr172 of CDK4 (as QMAL**pT**PVVV), which is said to be important for CDK4 activation and its downstream cell-cycle regulation, and is intimately cancer-associated (73). Of note, this phosphorylated residue was detectable at the HLA-peptidomics level, but not in the phosphoproteomics experiments. The unphosphorylated Thr172 of CDK4 is also detected in the Panc1 immunopeptidome as an overlapping peptide (ALTPVVVTL), which is recorded in the T-Antigen database (74) as a previously known immunogenic epitope. Another example is VLL**pS**PVPEL, a phosphopeptide derived from ANAPC1_552-560_, phosphorylated at Ser555. ANAPC1 is a cell-cycle-regulated E3 ubiquitin ligase, involved in metaphase-to-anaphase progression (75). It is suggested that this residue (S555) is phosphorylated by CDK1 (according to (46)), which is one of the major components of the G2/M checkpoint (73). Future studies may focus on the immunogenicity of these and other phosphopeptides to assess the therapeutic potential of their targeting (76).

We further analyzed the proteome and phosphoproteome of Panc1 and then relied on the Kinase Library tool (25, 26) to identify the kinases that are most likely responsible for the phosphosites we detected in the Panc1 immunopeptidome. Integration of Sites^Proteome^ and Sites^HLA^ revealed that, for a given phosphoantigen, a phosphosite is more likely to find its way to the immunopeptidome when its flanking sequences encompass both kinase substrate recognition and HLA-binding. We observed evidence of 203 kinases in the Panc1 proteomics/phosphoproteomics data and narrowed this to 100 differentially regulated kinases during IFN-γ treatment. A major group of kinases, linked to 311 of the detected sites, was the CMGC category. CMGC includes members of the CDK and CLK kinase families. As their names suggest, the CDK family, particularly CDK1, CDK2, CDK4, and CDK6, orchestrate the cell-cycle progression (73). In fact, the CDK and CLK motifs published in (25) show a prominent overrepresentation of Arg and Lys at pS/T+3, and moderate overrepresentation of these two residues at pS/T+2 and pS/T+4 (25). Of note, Sites^HLA^ that were predicted to be regulated by the CMGC kinase category also display a prominent overrepresentation of Lys at pS/T+4, but not at pS/T+2 and pS/T+3. This indicates the influence of HLA-A*11:01 binding, which permits a phosphoresidue at P4 of the immunopeptide, and requires a Lys or an Arg at 5 residues to its C-terminus (P9 or PΩ). This observation aligns very well with previous reports of phosphorylated immunopeptides (11, 17). For example, Mahoney et al. reported RVA**pS**PTSGV, and its C-term elongated counterpart RVA**pS**PTSGVK, where the former is an A2-binder, and the latter is an A3 or A11-binder (6). Similarly, pSer, mimicking a Glutamate residue, has also been shown to contribute an alternative anchor *in lieu* of the canonical Glutamate at P2 for HLA-B*40:02, demonstrating that phosphorylation may allow display of sequences that would otherwise be omitted from the peptide repertoire (59). In fact, any peptide, modified or not, is presented as a result of the amalgamation of several steps of the antigen processing pathway (1, 3).

Except for the HLA-B*40:02-bound peptides found with pSer as the P2 anchor residue (17, 59), in all the allotypes tested and all the peptides discovered, the phosphate group is thought to be solvent-exposed and TCR-accessible (11, 17, 56, 57, 59, 67, 77). At the same time, the phosphoryl moiety is shielded from phosphatases by the HLA molecule and is allowed to endure presentation (77). Furthermore, our observations suggest that the kinase expression profile of cancer cells, in conjunction with the expressed HLA allotypes, dictates how kinase activity is relayed to the immune system, making phosphoimmunopeptides a desirable choice for a personalized therapeutic design approach (62).

## Conflict of Interest

The authors declare the following financial interests/personal relationships which may be considered as potential competing interests: Anthony Purcell is a scientific advisor for Bioinformatics Solutions Inc (Canada), a shareholder and scientific advisor for Evaxion Biotech (Denmark), and a co-founder of Resseptor Therapeutics (Australia). The funders had no role in the design of the study; in the collection, analyses, or interpretation of data; in the writing of the manuscript; or in the decision to publish the results. J.P. and P.R. are employees of SCIEX and aided and provided early access to technology that is now commercially available. Neither had influence over the decision to publish.

## Acknowledgments

Parts of the visualizations were created using BioRender.com.

## Authors Contributions

A. W. P., and M. D. writing−original draft; A. W. P. project administration; A. W. P. validation; A. W. P. funding acquisition; A. W. P., N. P. C., S. H. R., M. D., P. T. I., J.P., and P.R. writing−review & editing; A. W. P., S. H. R., and P. T. I. supervision; A. W. P., J.P., and M. D. conceptualization; N. P. C. and M. D. visualization; S. H. R. and M. D. formal analysis; M. D., J.P., and P.R. methodology; M. D. data curation; M. D. investigation.

## Funding and Additional Information

A.W.P. is supported by an Australian National Health and Medical Research Council (NHMRC) Investigator Fellowship (2016596). We acknowledge additional grant support from the NHMRC (projects 2013631, 2029227). Computational resources were supported by the R@CMon/Monash Node of the Nectar Research Cloud, an initiative of the Australian Government’s Super Science Scheme and the Education Investment Fund.

## Abbreviations

EAD: Electron-Activated Dissociation
CID: Collision-Induced Dissociation
ExCID: EAD x CID
IFN-γ: Interferon-γ
HLA: Human Leukocyte Antigen
PTM: Post-Translational Modification
Zr-IMAC: Zirconium Immobilized Metal Affinity Chromatography
PSP: PhosphoSitePlus
Site^Proteome^: A phosphosite observed in a tryptic peptide (in a proteomics experiment)
Site^HLA^: A phosphosite observed in a phosphoimmunopeptide
Site^non-HLA^: A Site^Proteome^ that is not observed in a phosphoimmunopeptide

---

**Figure S1.**
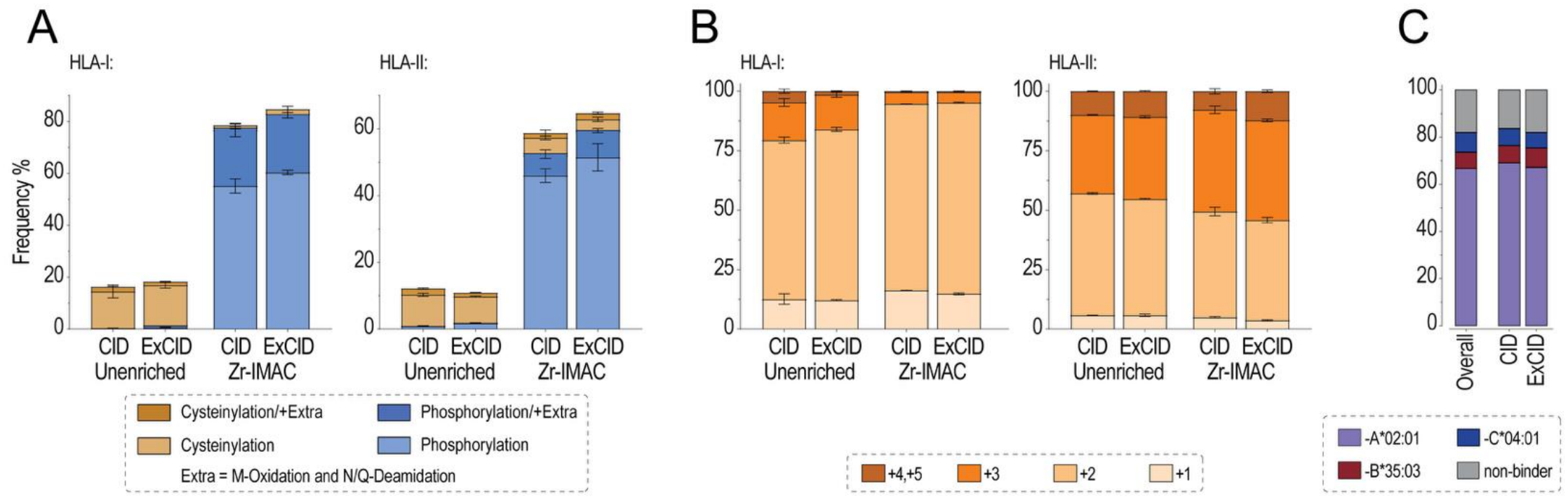
Class I and II HLA peptides were isolated from C1R-A*02:01 transfectant. Tandem mass spectra of unenriched and Zr-IMAC-enriched peptides were acquired with the optimum ExCID method (KE=6 eV and rxn=20 ms). **A**) The bar charts demonstrate the ratio of identified PTM peptides, indicating a successful enrichment of phosphopeptides from the HLA-bound peptide mixtures. Furthermore, ExCID outperformed CID in identifying phosphoimmunopeptides, especially in Zr-IMAC-enriched samples. Note: The frequency here is calculated as the proportion of peptides carrying at least one modification. **B**) ExCID acquisitions do not majorly alter the charge distribution of identified peptides, compared to the CID-identified peptides. **C**) Binding preference of C1R-A2 HLA class I phosphoimmunopeptides was predicted using NetMHCPhosPan-1.0; C1R-A2 expresses HLA-A*02:01 (transfected) and a small amount of its endogenous HLA-B*35:03 and HLA-C*04:01 from their native genomic loci.

**Figure S2.**
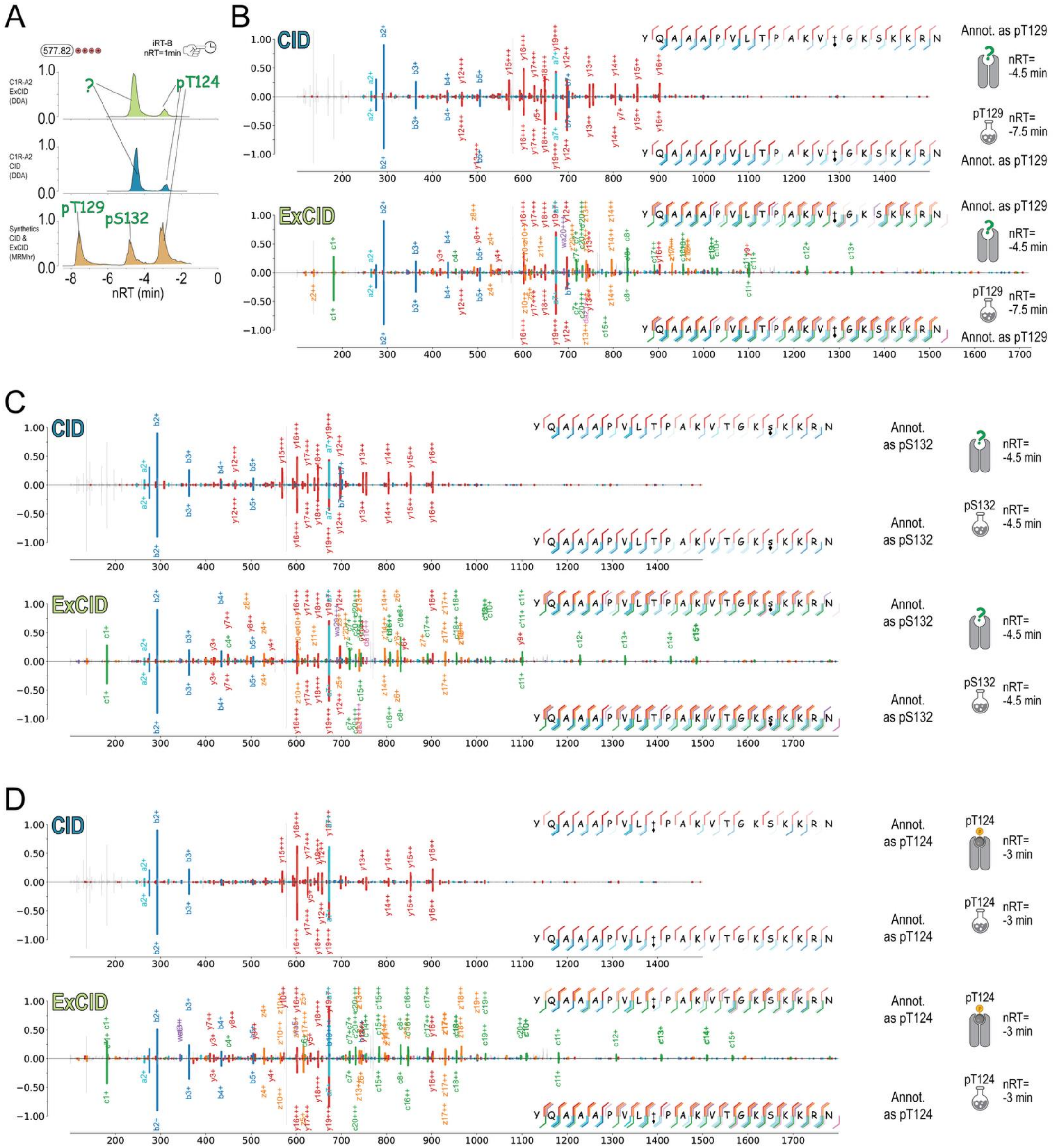
Supplemental spectra mirror plots relevant to Figure 2. **A**) The same XIC plots are shown here to aid in the interpretation of the results. **B**) The MS/MS spectra (top: CID, bottom: ExCID) of the variant in question (nRT = ∼-5 to ∼-4.5 min) is plotted against CID and ExCID spectra of the synthetic p-T129 peptide. Sequence coverages clearly show that ExCID spectra of the naturally presented variant and the synthetic peptide, is not in favor of p-T129 peptide, and that CID completely fails to differentiate them. The same approach for **C**) variant in question vs. synthetic p-S132, and **D**) naturally presented p-T124 vs. synthetic p-T124, again demonstrates CID as incapable of isomer differentiation. Yet, ExCID provided irrefutable spectral evidence to accurately substantiate site localizations. Note: Fragments with neutral losses or below 1% intensity are colored based on the fragment type, yet are not annotated. Spectra are zoomed and intensities are normalized to the highest abundant annotated peak. Peptide sequences decorated with observed fragment bundles are displayed within the corresponding spectra; color saturation corresponds to normalized intensities of the observed ions. The HLA icon represents naturally presented peptides and the round flask icon represents synthetic peptides.

**Figure S3.**
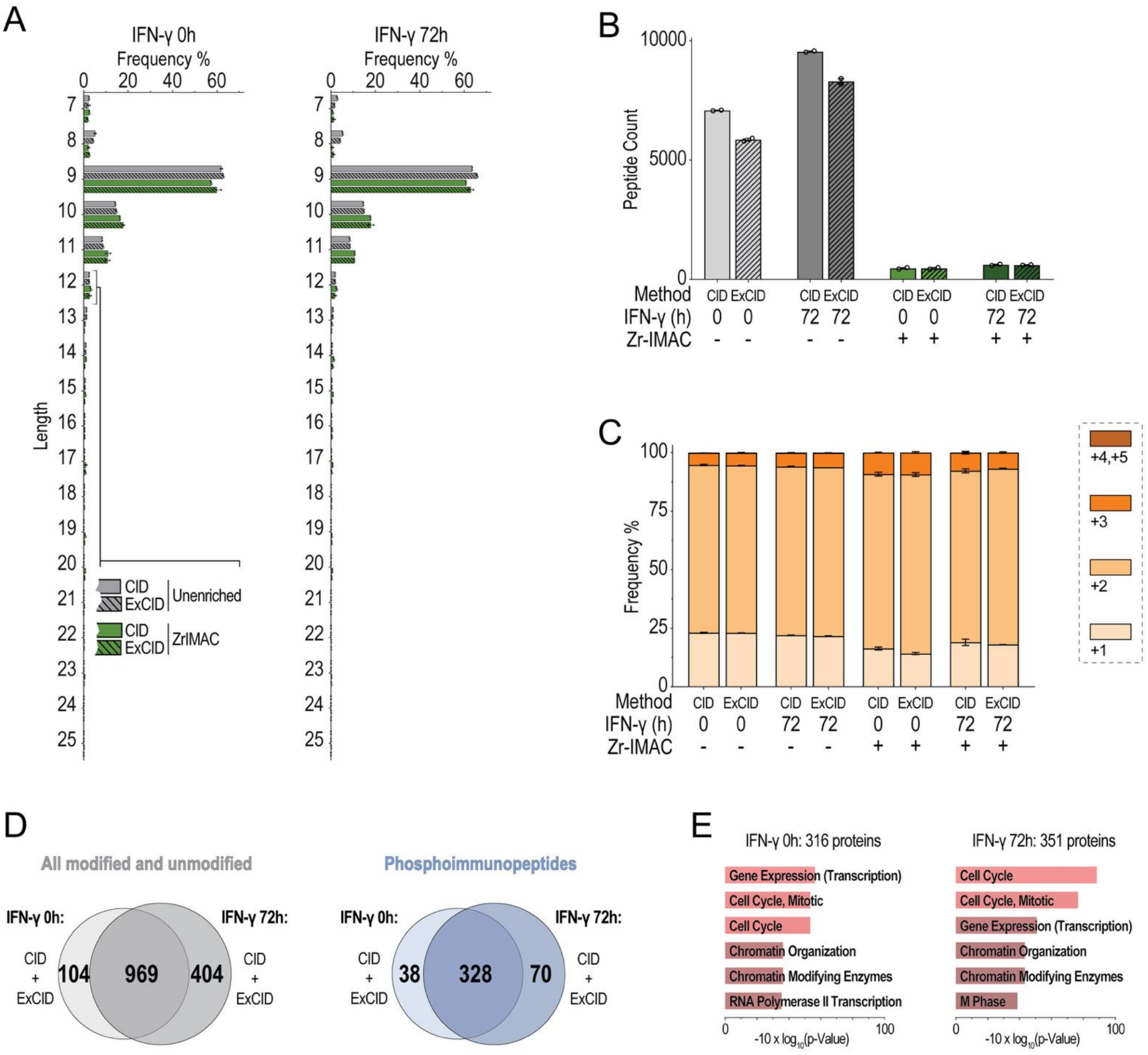
**A**) The length distributions of HLA peptides identified in IFN-γ-treated (right) and untreated (left) Panc1 cells follow that of HLA class I, with a single mode at 9-mers. **B**) Bar charts demonstrate the total number of peptides identified across the experimental groups. **C**) The charge distribution of identified peptides demonstrates that no biases are introduced by the choice of fragmentation strategy. Note: In panels **B** and **C**, the triplet factors (ion activation method, IFN-γ treatment in hours, and whether peptides were enriched with Zr-IMAC) in the x-axis represent the experimental groups. In the bar charts, bars represent the mean, the error bars demonstrate standard error of the mean (± SEM), and wherever possible, the two technical replicates of each group were depicted with small circles. **D**) The Venn diagrams demonstrate overlaps of all (modified and unmodified, left) and phosphoimmunopeptides (right), derived from source proteins of phosphoimmunopeptides, presented before and after IFN-γ treatment. **E**) The horizontal bar charts represent the top six overrepresented Reactome pathways, as determined via EnrichR, for source proteins of the phosphoimmunopeptidome before and after IFN-γ treatment.

**Figure S4.**
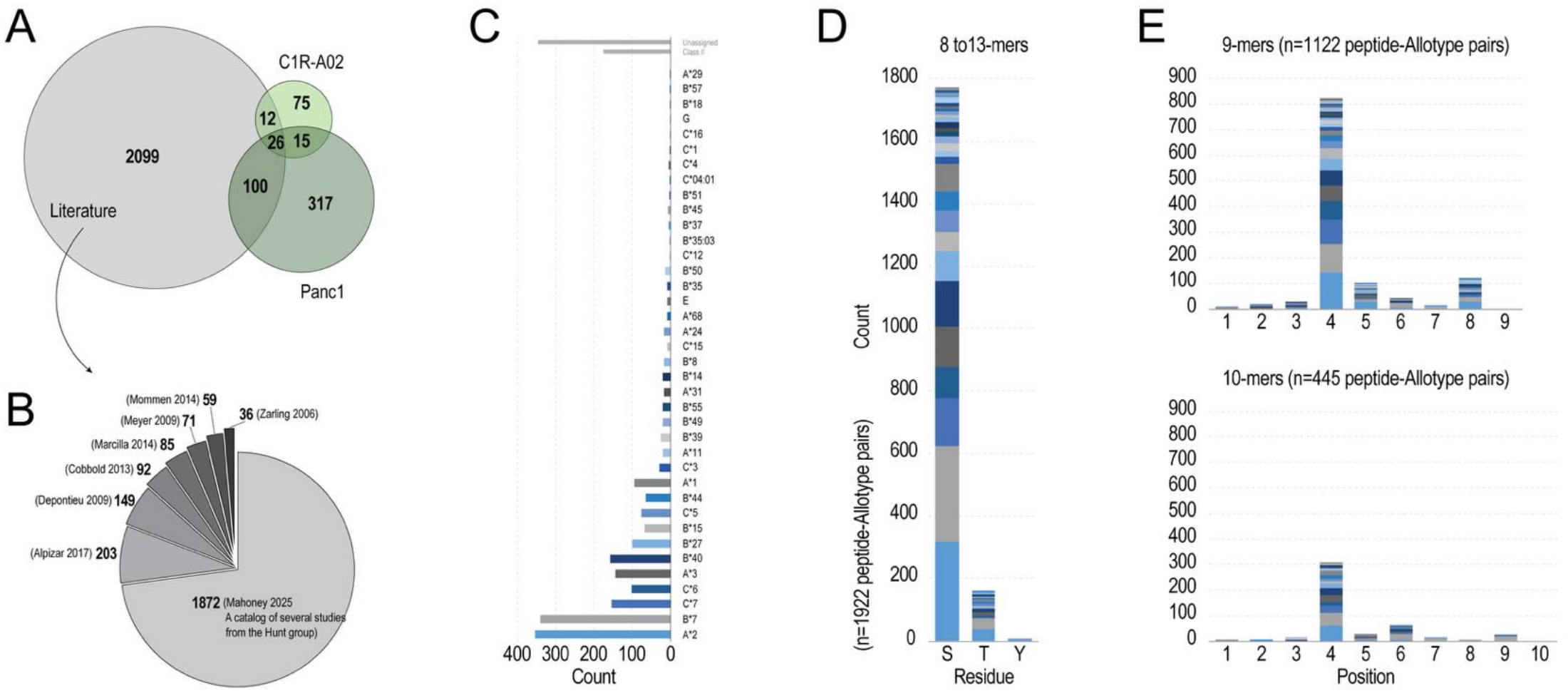
Comparison of phosphopeptides identified in our study, compared with those found in the literature. **A**) The Venn diagram shows the overlap of phosphoimmunopeptides we identified in C1R-A02 and Panc1 cells, compared with the phosphoimmunopeptides reported in the literature. Note: C1R-A02 and literature peptides include both HLA class I and II peptides. The numbers represent unique phosphoimmunopeptide sequences, irrespective of the binding status and the study from which they were extracted. **B**) The number of unique phosphoimmunopeptide sequences extracted from each of the cited phosphoimmunopeptidomics studies. Note: Mahoney 2025 is a catalog of all the modified immunopeptides characterized across several projects from the Hunt laboratory. **C**) The bar chart illustrates the number of unique HLA class I phosphoimmunopeptides reported in the literature with specific binding preferences; only 8– to 13-mer peptides were included. Note: Peptides with more than one allotype preference were assigned to all the reported allotypes. The HLA class II peptides, as well as peptides without allotype assignment, were excluded from the following analyses. The color scheme remains consistent in the following panels. **D**) 1739 phosphopeptides (literature group), forming 1922 phosphopeptide-allotype pairs, predominantly carry the phosphoryl moiety on Ser, followed by Thr, and Tyr residues. **E**) Focusing on the 9– and 10-mers, we can see that across the reported peptide-allotype pairs, phosphoresidues predominantly occupy the solvent-exposed residues (positions 4, 5, 6, and 8).

**Figure S5.**
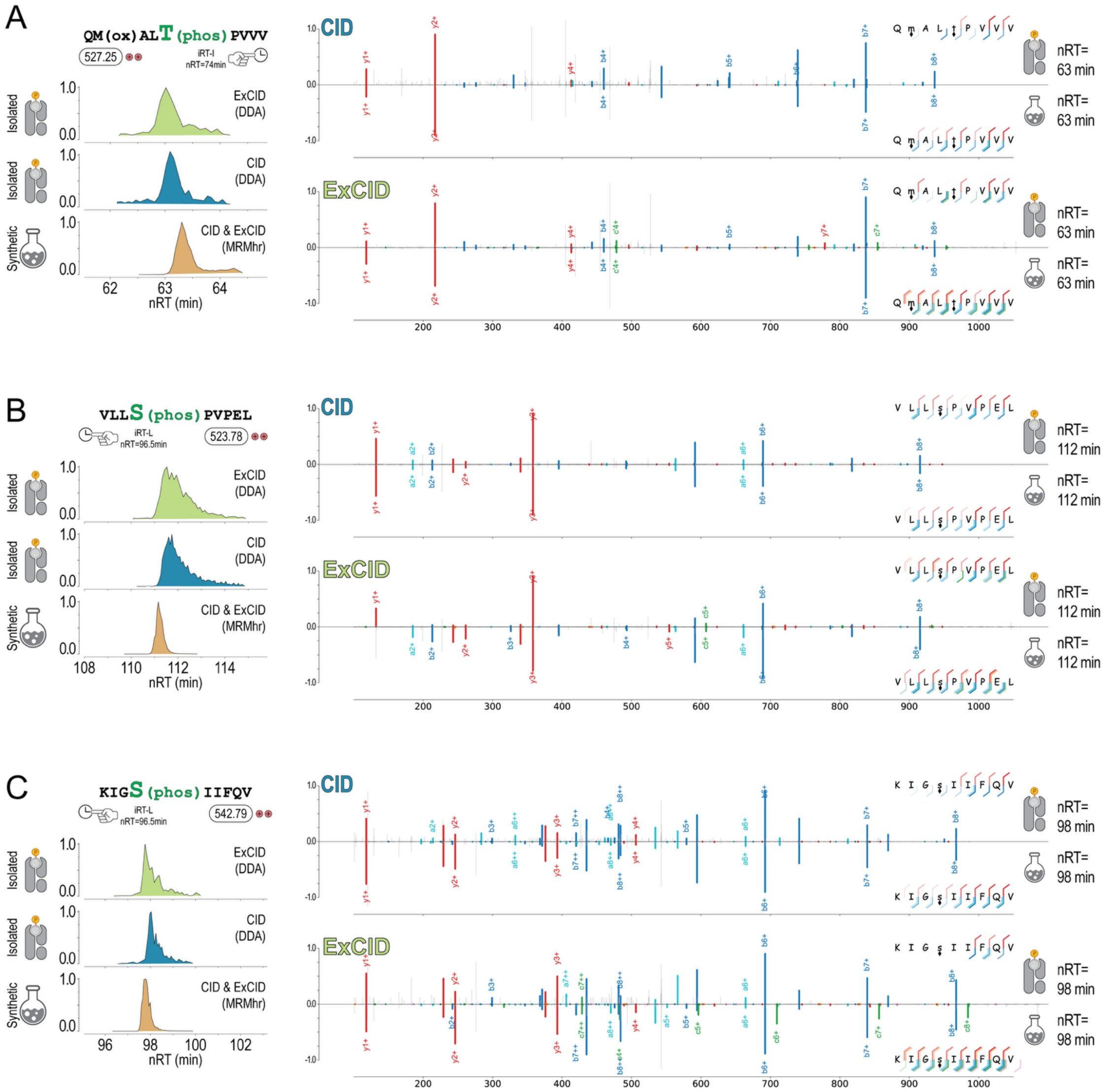
Three example phosphorylated HLA peptides that were identified in Zr-IMAC-enriched class I peptides isolated from Panc1 and C1R-A02 cells (**A** and **B**) or only in C1R-A02 (**C**); XIC and spectra were extracted from the C1R-A02 dataset. Right-side sub-panels illustrate the extracted-ion chromatograms (XIC) of **A**) Q**M^(ox)^**AL**T^(phos)^**PVVV (CDK4_168-176_), **B**) VLL**S^(phos)^**PVPEL (ANAPC1_552-560_), and **C**) KIG**S^(phos)^**IIFQV (PARP14_1223-1231_), respectively. The top and middle axes display the XICs in ExCID and CID acquisitions, respectively (Zr-IMAC-enriched naturally presented class I peptides). The bottom XICs show the synthetic counterparts, with both CID and ExCID fragmentation in MRMhr MS/MS acquisitions. The y-axes are the normalized intensities, and the x-axes are iRT-normalized retention times (nRT). The precursor m/z values, charges, and the nearest iRT peptide are bannered over the plots. Left-side sub-panels illustrate MS/MS mirror plots of **A**) Q**M^(ox)^**AL**T^(phos)^**PVVV (CDK4_168-176_), **B**) VLL**S^(phos)^**PVPEL (ANAPC1_552-560_), and **C**) KIG**S^(phos)^**IIFQV (PARP14_1223-1231_), respectively. Each CID or ExCID mirror plot displays the experimental spectra of isolated peptides on the positive y-axis, and the experimental spectra of the synthetic counterpart on the negative y-axis. Ions are annotated with a 50 ppm tolerance. Fragments with neutral losses or below 1% intensity are colored based on the fragment type, yet are not annotated. Spectra are zoomed and intensities are normalized to the highest abundant annotated peak. Peptide sequences decorated with observed fragment ion series are displayed within the corresponding spectra; color saturation corresponds to normalized intensities of the observed ions. The HLA icon represents naturally presented peptides and the round flask icon represents synthetic peptides.

**Figure S6.**
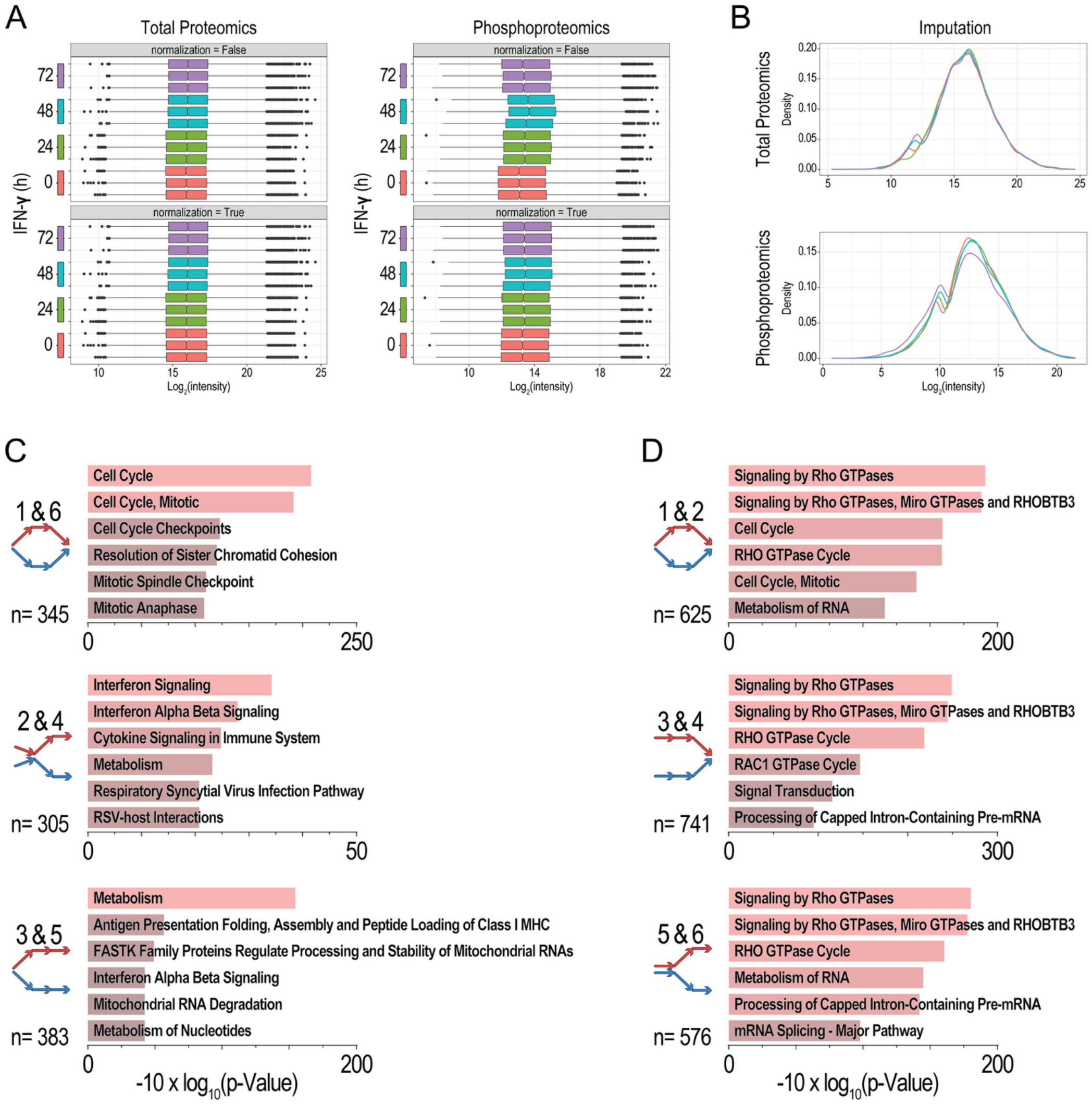
The **A**) normalization plots and **B**) imputation plots of total proteomics and phosphoproteomics analyses. **A**) The log2(intensity) of proteins and phosphosites of each replicate was plotted as a box plot, before (top: normalization=False) and after (bottom: normalization=True) applying the vsn technique. As per these plots, we performed differential expression analyses on total proteomics experiments without normalization, and on phosphoproteomics experiments after applying the vsn normalization. **B**) The imputation plots demonstrate that the log2(intensity) histograms of the total (top) and phosphoproteomics (bottom) experiments were not severely affected by the imputation process. **C** and **D**) Time clusters of each heatmap in Figure 4B were paired based on having similar temporal responses but in opposite directions, as shown to the left of the bar charts. Gene sets of these temporally co-regulated proteins (**C**) and phosphosites (**D**) were analyzed for overrepresentation of Reactome pathways via EnrichR. Overrepresented terms are ranked based on adjusted p-values calculated in EnrichR.

